# Shared behavioral effects conceal distinct neural signatures of MDMA and methylone

**DOI:** 10.64898/2026.12.05.771433

**Authors:** Axel F. Rosado, Anne George, Farid Aboharb, Alex C. Kwan, Christopher Pittenger, John H. Krystal, Alfred P. Kaye

**Affiliations:** Department of Psychiatry, Yale University School of Medicine, New Haven, CT, USA; Interdepartmental Neuroscience Program, Yale University School of Medicine, New Haven, CT, USA; Meinig School of Biomedical Engineering, Cornell University, Ithaca, NY, USA; Weill Cornell Medicine/Rockefeller/Sloan-Kettering Tri-Institutional MD/PhD Program, New York, NY, USA; Department of Psychiatry, Weill Cornell Medicine, New York, NY, USA; Wu Tsai Institute, Yale University, New Haven, CT, USA; Department of Neuroscience, Yale University School of Medicine, New Haven, CT, USA; Department of Psychology, Yale University, New Haven, CT, USA; Center for Brain and Mind Health, Yale University School of Medicine, New Haven, CT, USA; Department of Comparative Medicine, Yale University School of Medicine, New Haven, CT, USA

**Author notes:** These authors contributed equally to this work (Axel F. Rosado, Anne George). **Corresponding Author:** Alfred Kaye.

## Abstract

**BACKGROUND:** MDMA and methylone are structural analogs in the entactogen class of drugs. Although both compounds show efficacy in the treatment of posttraumatic stress disorder and in facilitating fear extinction, their pharmacological differences, and the necessity of co-administration with therapy are unknown.

**METHODS:** We compared MDMA and methylone in serotonin-2A behavioral effects (head-twitch responses; n = 24) and fear extinction (n = 32) in male and female mice. In a separate cohort (n=48) we administered drug with or without extinction training followed by whole brain mapping of immediate-early gene and somatostatin neuron expression mapping across 315 brain regions. A machine learning platform and multivariate statistical model are used to define multiscale activation patterns that are shared by and distinguish the compounds.

**RESULTS:** Entactogens enhanced fear extinction recall similarly, while suppressing serotonin-2A related head-twitch behavior. Brain regional activation patterns strongly distinguished MDMA, methylone, and vehicle; extinction affected the drug effect for MDMA but not methylone. While thalamic activation characterized the effect of both compounds, significant differences were observed in hippocampal, septal, and thalamic regions. Machine learning (explainable AI) approaches identified hippocampal CA1, a core region in contextual memory, as a significant discrepancy between MDMA (increased) and methylone (decreased). Somatostatin interneuron activation across cortex was suppressed by both drugs, but hippocampal somatostatin neuron suppression was stronger with MDMA then methylone.

**CONCLUSIONS:** Structurally related entactogens MDMA and methylone share effects on learned fear suppression but have distinct brain activity patterns and effects on SST neuron populations. Machine-learning enhanced brain-wide cellular mapping revealed a hippocampal CA1 locus of distinction between these two drugs, which may inform the development of next-generation therapeutics for posttraumatic stress disorder.

## INTRODUCTION

Posttraumatic stress disorder (PTSD) is characterized by fear memories that resist extinction.^1,2^ Current approved treatments consist of exposure-based therapies that depend on extinction learning,^3^ but nearly half of treated patients do not show significant clinical improvement.^4^ This issue motivated interest in pharmacological agents as adjunctive treatment given alongside therapy to enhance extinction learning.

In this context, MDMA and methylone have emerged as promising therapeutic candidates.^5,6^ Methylone is the β-keto analog of MDMA, differing only by a single ketone group on the side chain.^7^ Both compounds have shown efficacy in facilitating fear extinction learning in mice.^8–11^ In PTSD clinical trials, two phase 3 trials reported efficacy of MDMA paired with psychotherapy in decreasing PTSD symptoms,^12,13^ such that by study end, 67-71% no longer met PTSD criteria. Methylone has also shown similar positive phase 2 results,^14^ with the benefit of shorter subjective effects duration.^15^ Despite these results, the FDA issued a Complete Response Letter for MDMA, citing concerns about blinding, participant expectancy, and the difficulty of parsing drug effects from psychotherapy.^16^ In the meantime, methylone received Breakthrough Therapy designation for PTSD in July 2025^17^ and one of three national priority vouchers issued by the FDA for PTSD treatment in April 2026.^18^

Despite their minimal structure difference, the two molecules adopt substantially different conformations, associated with divergent receptor profiles.^7^ In vitro, both act as monoamine transporter substrates, increasing serotonin (5-HT), norepinephrine (NE), and dopamine (DA) through reversal of transporter-mediated efflux,^19,20^ but methylone emphasizes NE transporter activity and lacks both the 5-HT_2A/2C_ affinity and the vesicular monoamine transporter 2 (VMAT2) interaction that MDMA possesses.^7,21–25^ In vivo, both compounds elevate 5-HT and NE in the medial prefrontal cortex (mPFC) and evoke minimal head-twitch response.^26^

Although MDMA and methylone produce comparable clinical outcomes, it is not yet clear whether they engage cortico-limbic circuits similarly. Extinction depends on activity across prefrontal, amygdalar and hippocampal regions,^27,28^ but the pattern in which these regions are activated can impact on how the extinction memory is preserved. Given that entactogens are quickly advancing through clinical trials, it’s imperative to determine how these pharmacological adjunctive strategies may facilitate patient selection optimization and overall treatment planning.

To address this gap, we used brain-wide light sheet mapping of c-Fos, which provides a high-dimensional, cellular-resolution readout of drug action, combined with machine learning to discriminate region-specific brain activity among related psychoactive compounds.^29,30^ We additionally labeled somatostatin-expressing interneurons (SST), because SST interneurons act as active participants in fear learning, encoding fear memory and gating the output of fear circuits through disinhibition of principal neurons.^31–33^

Here, we administered MDMA or methylone to fear conditioned mice before or after extinction learning and mapped both markers across 315 brain regions. The two compounds were indistinguishable in head-twitch response and freezing during extinction recall. However, permutation-based multivariate test and classifier trained on brain-wide c-Fos distributions distinguished the two compounds with 88–91% accuracy. Hippocampal, septal, and thalamic regions contributed most to this separation, with MDMA producing higher overall c-Fos expression while methylone activated SST to a greater extent. Together, these findings show that MDMA and methylone can be distinguished by brain-wide cFos patterns and differential SST recruitment.

## METHODS AND MATERIALS

### Animals

C57BL6/J mice were purchased from Jackson Laboratories at 8 weeks of age. Animals were group housed, kept on a 12 h/12 h light-dark cycle, and provided ad libitum chow and water. Both male and female mice were used for all experiments, which were performed during the light cycle (7:00–19:00) to maintain standardized and reproducible experimental conditions. The study was not powered to test sex as a primary biological variable. All experiments were performed in accordance with protocols approved by the Yale Institutional Animal Care and Use Committee (Approval No. 20381).

### Drug preparation and administration

Drugs were administered intraperitoneally (i.p.; 0.01 mL/kg) using insulin syringes. MDMA (34480) and methylone (10986) (Cayman Chemical, Ann Arbor, MI) were dissolved in saline. MDMA was given at 7.8 mg/kg and methylone at 10 mg/kg throughout. For HTR, drugs were given immediately before testing. In fear conditioning, both drugs were administered 30 min before extinction training. For whole-brain imaging, drugs were administered 120 min before brain collection, animals began extinction training 30 min after injection and were returned to the home cage for the remaining 90 min. Doses and timing were based on prior literature pharmacology.^8–10,34^

### Head twitch response

Small magnets (SuperMagnetMan, N45, 3 mm diameter, 0.5 mm thickness) were glued to ear tags (Stoelting, La Pias Aluminum Ear Tags) for the automated HTR behavior assay, and mice were ear tagged 3 days before testing. The experimental setup was adapted from Gonzales-Maeso^35^ and Kwan,^36^ including the apparatus and the MATLAB code used for analysis. Total counts were quantified over 10 min. Plastic boxes were cleaned with 70% ethanol between recordings.

### Fear conditioning

On Day 1, mice underwent fear conditioning (Med Associates chamber) in context A (opaque white wall, eucalyptus scent). After 120 s, a 30 s tone (79.5–80.5 dB, 5.5 kHz) was presented and co-terminated with a 1 s, 1 mA foot shock, the session ended 120 s later. On Day 2, mice received MDMA (7.8 mg/kg), methylone (10 mg/kg), or saline 30 min before extinction training in context B (no wall, orange scent). After 120 s, six 30 s tones were presented with 45–75 s intertrial intervals, and the session ended 120 s after the last tone. The Day 3 extinction recall session was identical to Day 2 with no drug administered. Chambers were cleaned with 70% ethanol after conditioning and Formula 409 after extinction sessions. Freezing was quantified with VideoFreeze and defined as immobility >1 s, locomotion was quantified as total distance traveled.

### Tissue Collection and Imaging

Two hours after drug administration, mice were anesthetized and transcardially perfused with phosphate-buffered saline followed by 4% paraformaldehyde. All brains were shipped to LifeCanvas Technologies, where they were preserved with SHIELD, delipidated, immunolabeled for c-Fos and somatostatin using eFLASH on a SmartBatch+ device and imaged on a SmartSPIM light sheet microscope. Registration to the Allen Mouse Brain Common Coordinate Framework and automated cell detection were performed by LifeCanvas Technologies. Cells were scored as double positive when within 8 µm of a cell center in the other channel. Details are provided in the Supplement.

### Data Preprocessing

Left and right hemisphere counts were summed and mapped to the 315 Allen summary structures. Volumes were computed as count/density. For the c-Fos analysis, each region’s count was normalized, power transformed and robustly scaled, generating the c-Fos scores used in all analyses. For the SST, each region’s count was transformed and scaled as for c-Fos. all brains were processed together. Details are provided in the Supplement.

### Machine Learning Pipeline

The classification pipeline follows Aboharb et al. ^29^, with modifications to account for our drug x extinction design. Each animal’s total c-Fos^+^ count was preprocessed, then informative regions were selected by the Boruta procedure and used to fit a multinomial logistic regression. Feature contributions were quantified by Shapley additive explanation with correlation-dependent perturbation (explainable AI). Details are provided in the Supplement.

### Statistics

Behavioral data and total cell counts were analyzed in Prism (GraphPad) by one-way or two-way ANOVA with Tukey’s multiple comparisons test, with Kruskal–Wallis and Levene’s tests when indicated. Multivariate comparisons used PERMANOVA on Euclidean distances, with PERMDISP for dispersion. One vs. one comparison were corrected by Benjamini–Hochberg. The crossed design was tested by two-way PERMANOVA with Freedman–Lane permutation. Regional SST differences were tested by Mann–Whitney U with Benjamini–Hochberg correction. Details are provided in the Supplement.

## RESULTS

### MDMA and methylone produce similar behavioral outcomes with similar c-Fos and SST expression

MDMA and methylone have emerged as promising therapeutic candidates for PTSD,^12,13^ however their chemical structure differs by a ketone group on the side chain^5–7^ (**Figure 1A**). To determine whether this alteration in structure alters behavioral output, we compared MDMA (7.8 mg/kg) and methylone (10 mg/kg) on the head-twitch response (HTR) and on cue-elicited freezing during extinction recall. HTR was measured over 10 min following i.p. administration using an automated magnetometer system (**Figure 1B**). Both compounds reduced HTR counts relative to saline (both p < 0.0001) and did not differ from one another (p = 0.9238). For fear extinction, mice underwent auditory fear conditioning in context A on Day 1, received saline, MDMA, or methylone 30 min before extinction training in context B on Day 2, and were tested for extinction recall on Day 3 (**Figure 1C**). Both entactogens reduced cue-elicited freezing during recall relative to saline (MDMA p = 0.0272; methylone p = 0.0050), again with no difference between them (p = 0.8218). MDMA and methylone therefore produce comparable outcomes on both behavioral assays.

**Figure 1.**
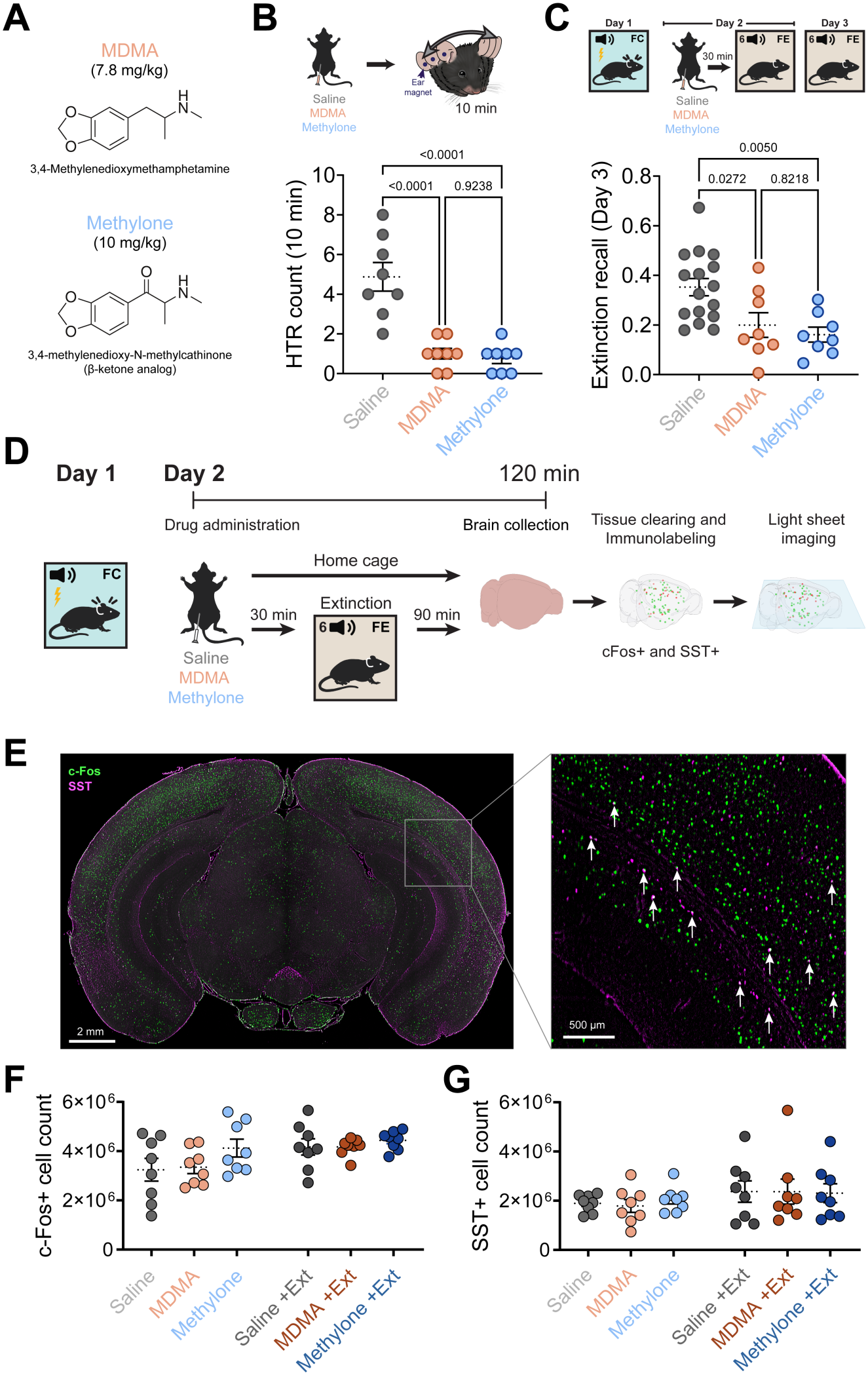
MDMA and methylone produce equivalent behavioral and total c-Fos^+^ and SST^+^ cell counts response. (A) Chemical structures of MDMA (3,4-methylenedioxymethamphetamine) and methylone (3,4-methylenedioxy-N-methylcathinone), which differ by a single ketone group on the side chain. (B) Top: Head-twitch response (HTR) assay schematic. HTR was recorded for 10 min following intraperitoneal administration. Bottom: HTR counts for saline, MDMA (7.8 mg/kg) and methylone (10 mg/kg); n = 8 per group (4 male, 4 female), one-way ANOVA with Tukey’s multiple comparisons test. (C) Top: Fear extinction experimental design: auditory fear conditioning in context A on Day 1, drug administration 30 min before extinction training in context B on Day 2, extinction recall test on Day 3. Bottom: cue-elicited freezing during extinction recall, expressed as a proportion; n = 16 saline (8 male, 8 female) and n = 8 per drug group (4 male, 4 female), one-way ANOVA with Tukey’s multiple comparisons test. (D) Design of the brain-wide imaging experiment: mice underwent fear conditioning on Day 1 and received saline, MDMA or methylone on Day 2, then either remained in the home cage or underwent extinction training beginning 30 min after injection (+extinction). All animals were perfused 120 min after drug administration, and brains were cleared, immunolabeled for c-Fos and SST, and imaged by light-sheet fluorescence microscopy. (E) Representative coronal optical section showing c-Fos (green) and SST (magenta) immunolabeling, with the boxed region shown at higher magnification on the right and arrows marking SST^+^c-Fos^+^ co-labeled neurons. Images were acquired at 1.8 μm per pixel in x and y with 4 μm z steps, scale bars, 2 mm (left) and 500 μm (right). (F, G) Total c-Fos^+^ (F) and SST^+^ (G) cell counts per brain for all six groups. n = 8 per group (3–5 of each sex), two-way ANOVA with drug and extinction condition as factors followed by Tukey’s multiple comparisons test. Dots indicates individual animals. Data are mean ± SEM.

We next mapped brain-wide c-Fos and SST expression using the same paradigm (Figure 1D). Mice underwent fear conditioning on Day 1, received saline, MDMA, or methylone on Day 2 before assignment either back to their home cage, or to an extinction condition, in which extinction training began 30 min after injection. All animals were perfused 120 min after drug administration. Brains were processed by LifeCanvas Technologies (see Methods) for SHIELD clearing, eFLASH active immunolabeling against c-Fos and SST, and light-sheet fluorescence imaging, yielding cellular-resolution maps of both markers registered to the Allen Mouse Brain Atlas. Dual labeling resolved c-Fos^+^ nuclei, SST^+^ somata, and co-labeled SST^+^c-Fos^+^ neurons throughout the brain (Figure 1E, arrows). No differences were detected across groups for total c-Fos+ and SST+ cell counts (Figure 1F, G), indicating that overall c-Fos and SST expression did not differ based on the drug delivered or extinction exposure.

### MDMA and methylone produce distinguishable brain-wide c-Fos patterns

Having found no differences in total c-Fos^+^ or SST^+^ cell counts, we next asked whether the two entactogens could be distinguished by the regional distribution of c-Fos expression. Normalizing each region’s c-Fos^+^ count by the total count of that brain and by the region’s volume yielded a c-Fos^+^ cell density for every region in every animal (**Figure S1**). Density was generally high in the isocortex, olfactory areas, hippocampal formation, striatum and pallidum, and thalamus, and lower in the midbrain, hindbrain, and cerebellum. Expressed as a log ratio to the home cage saline group (**Figure S2**), both entactogens, with and without extinction, showed higher relative density across the thalamus and cerebellum and lower relative density across sensory trigeminal and medullary structures, with MDMA and methylone producing broadly similar but non-identical patterns.

For statistical analysis, the per-region c-Fos^+^ counts underwent preprocessing consisting of normalization of each region’s count by the total across all summary structures, Yeo-Johnson power transformation with lambda fit independently per region by maximum likelihood, and robust scaling by the per-region median and interquartile range (see Methods)^29^. This reduced the median absolute per-region skew from 0.67 to 0.03 and the ratio of highest to lowest per-region standard deviation from 18,258-fold to 2.4-fold. The preprocessed dataset is referred as c-Fos scores. To visualize how the groups relate to each other, we performed a linear discriminant analysis (LDA) of the 315 region’s c-Fos scores and plotted the top two linear discriminants across all animals (**Figure 2A**). The LDA shows a clear separation from saline-treated to entactogens-treated animals, with methylone sitting in between the MDMA and saline groups. Next, we performed a PERMANOVA on the dataset, confirming that the groups produce significant distinct overall c-Fos scores (pseudo-F(5,42) = 2.951, R^2^ = 0.260, P < 0.0001). The analysis also showed that the groups have a significant difference in dispersion (PERMDISP F = 7.550, P = 0.0010).

**Figure 2.**
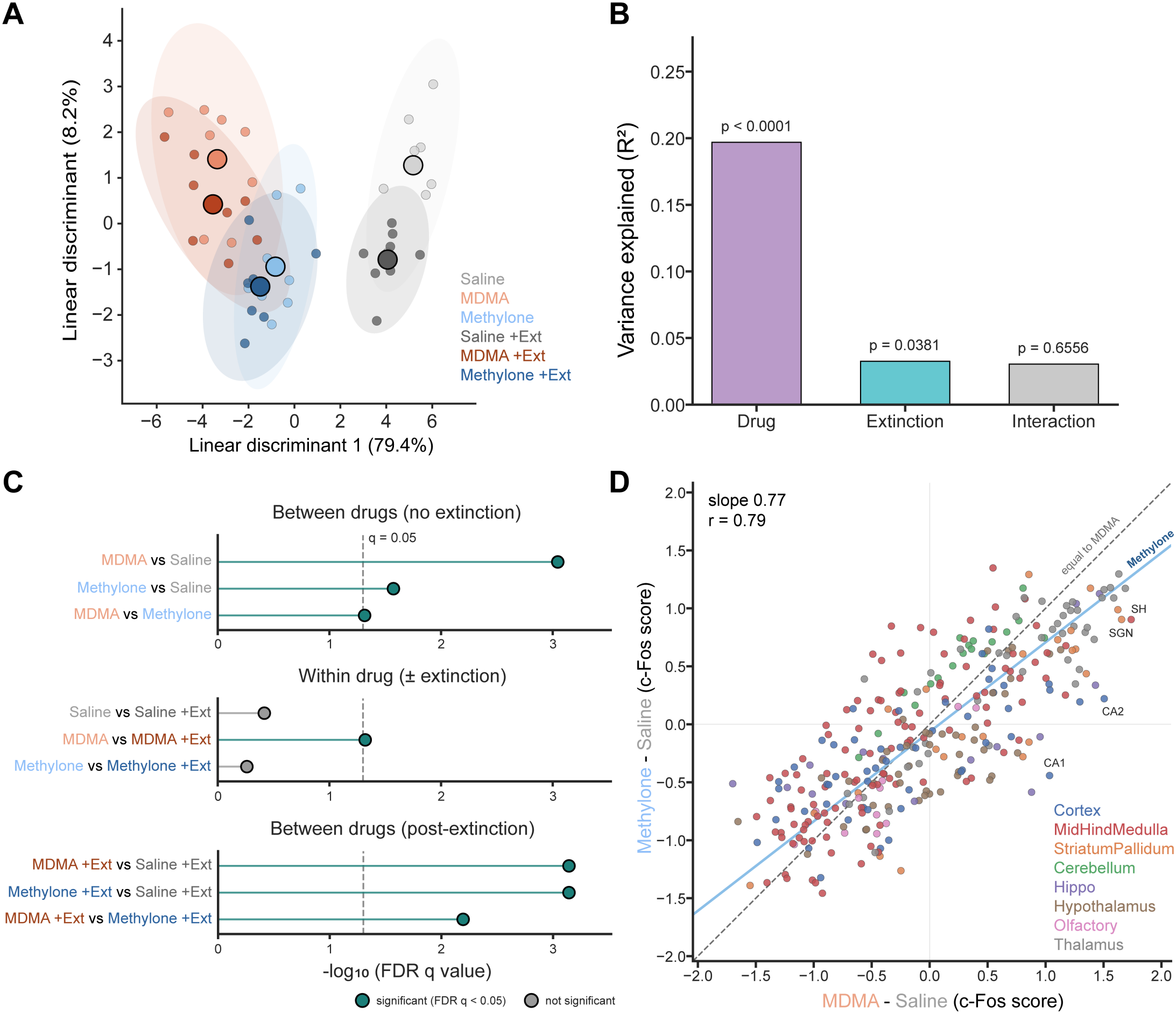
Brain-wide c-Fos patterns separate MDMA from methylone. (A) Linear discriminant analysis of c-Fos scores across all 315 summary structures, projected onto the first two discriminants, with percentages indicating the share of between-group variance captured by each. Shaded areas indicate 95% data ellipses. (B) Variance in brain-wide c-Fos scores explained by drug, extinction, and their interaction in a two-way PERMANOVA. (C) Nine planned one-versus-one PERMANOVA comparisons, plotted as −log_10_ of the Benjamini–Hochberg-corrected q value and grouped by question: between drugs without extinction (top), within drug with and without extinction (middle), and between drugs after extinction (bottom). Significant after correction q = 0.05 (D) Regression plot comparing the two entactogens, in which each point is one of 315 brain regions colored by brain area and the axes show each drug’s mean c-Fos score minus that of the corresponding vehicle group. Dashed line, identity (equal amplitude). Solid line, errors-in-variables (Deming) fit across all 315 regions with no region selection at any stage. Slope with 2.5th–97.5th percentile of 2,000 bootstrap resamples over animals inset. Labeled regions are those reaching q < 0.05 in the direct region-level comparison. PERMANOVA and PERMDISP in A–C were computed on Euclidean distances between animals across all 315 regions with 99,999 permutations and a fixed random seed. Significance is reported as q < 0.05 (FDR). n = 8 per group.

Analyzing each factor separately (Figure 2B), drug accounted for the largest share of variance (pseudo-F(2,42) = 5.588, R^2^ = 0.1969, P < 0.0001), extinction accounted for a smaller but significant share (pseudo-F(1,42) = 1.849, R^2^ = 0.0326, P = 0.0381), and the drug × extinction interaction was not significant (pseudo-F(2,42) = 0.864, R^2^ = 0.0305, P = 0.6556). We then tested nine planned one-versus-one comparisons. Between drugs (no extinction) (Figure 2C, top), both entactogens separated from saline (MDMA vs. saline, q = 0.0009; methylone vs. saline, q = 0.0267), and MDMA separated from methylone (q = 0.0483). Within drug (± extinction) (Figure 2C, middle), only MDMA separated from its counterpart (q = 0.0478), while methylone (q = 0.5483) and saline (q = 0.3828) did not. Between drugs (post-extinction) (Figure 2C, bottom), the same pattern held with larger effect sizes (MDMA +Ext vs. saline +Ext, q = 0.0007; methylone +Ext vs. saline +Ext, q = 0.0007; MDMA +Ext vs. methylone +Ext, q = 0.0064). Next, we plotted the MDMA differences from saline against the methylone differences across the 315 regions (Figure 2D). The two entactogens produced similar differences from saline (r = 0,79), with a slope of 0.77 (95% CI 0.60–1.02), indicating no evidence of a divergence in amplitude. These results were maintained after extinction exposure (slope 0.84, 95% CI 0.72–1.03, r = 0.86; Figure S3). Therefore, the separation between groups indicated by the PERMANOVA emerges from specific regions.

### A machine learning pipeline classifies drug and extinction condition from brain-wide c-Fos expression

To identify which regions distinguish the six conditions, we applied the machine learning pipeline developed by Aboharb et al. ^29^. The pipeline uses the Boruta procedure to select which regions are informative of group identity, then trains a multinomial logistic regression model using 75% of the dataset from each group for parameters fitness. The remaining 25% dataset is used for classification to ensure no data leakage. This procedure is shuffled and repeated 100 times.

Using a confusion matrix to assess the predicted labels versus the true labels, we identify that the model was highly accurate in classifying all groups (Figure 3A), with the extinction groups producing a higher accuracy rate (MDMA +Ext = 69%; methylone +Ext = 67%; saline +Ext = 65%) compared to the no-extinction groups (MDMA = 58%; methylone = 51%; saline = 45%). Interestingly, the misclassifications were concentrated within each group and its extinction counterpart. Calculating the performance in terms of true positives relative to false positives (precision) and false negatives (recall), the model produced a mean precision-recall = 0.62 (Figure 3B). This measure shifted the ranking accuracy observed on the confusion matrix towards MDMA (0.78) and MDMA +Ext (0.69), while giving the lowest precision-recall to methylone (0.58) and methylone +Ext (0.48).

**Figure 3.**
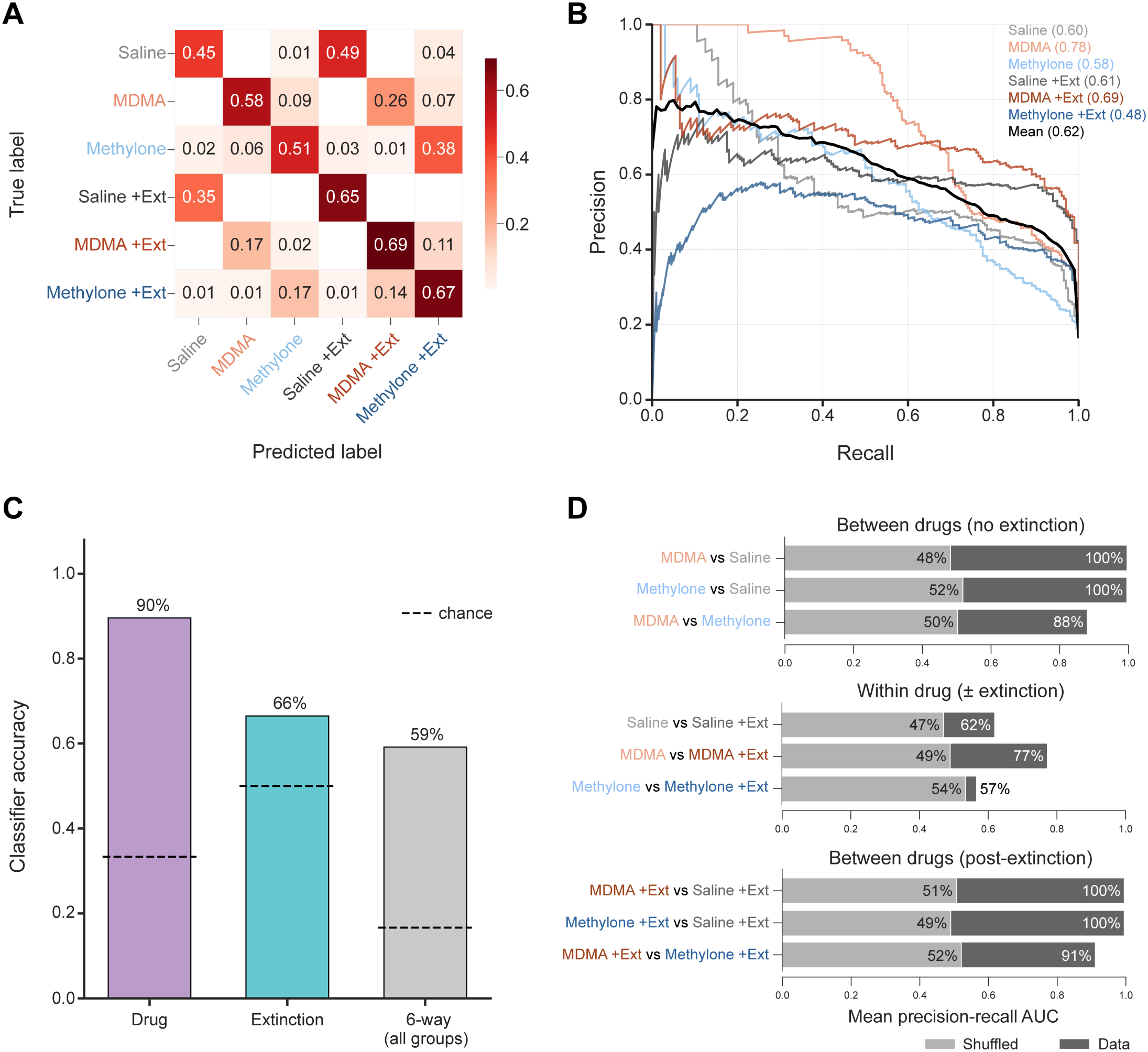
A classifier identifies drug and behavioral condition from brain-wide c-Fos expression. (A) Confusion matrix for six-way classification, averaged across 100 stratified cross-validation splits. Rows = true group. Columns = predicted group. Values are proportions and rows sum to 1. (B) Precision–recall curves for each group across all decision thresholds, pooled across the 100 splits, with the area under the curve for each group and their mean given in the legend. (C) Classification accuracy for drug identity, extinction experience, and the full six-way problem, with dashed lines indicating the corresponding chance levels (33.3%, 50% and 16.7%, respectively). (D) Mean precision–recall area under the curve for each of the nine one-versus-one classifiers, grouped as in Figure 2C. Dark bars = real data. Light bars = labels shuffled within each comparison. For each split, 75% of animals per group were used to fit preprocessing parameters, select regions by the Boruta procedure, and train a multinomial logistic regression, and the withheld 25% were passed through the same fitted procedure before classification. Values in A, C and D are means across the 100 splits, and real and label-shuffled data were analyzed identically. n = 8 per group.

Computing each factor separately, drug performed with 90% accuracy, while extinction performed with 66% (Figure 3C), indicating that the entactogens produce a highly identifiable brain-wide c-Fos compared to saline. Next, we focused the classifier on one-versus-one comparisons. The between drugs (no extinction) classification performed at ceiling levels for MDMA versus saline (100%) and methylone versus saline (100%), while classifying MDMA versus methylone at 88% (Figure 3D, top). The within drug (± extinction) performed at lower levels for MDMA (77%), saline (62%), and methylone (57%) (Figure 3D, middle). The between drugs (post-extinction) maintained the ceiling levels accuracy for both entactogens versus saline (100%), while raising the accuracy from one another to 91% (Figure 3D, bottom). All the control analyses confirmed that shuffling the labels promote at chance levels for the confusion matrix (Figure S4A) and the precision–recall curve (Figure S4B). The number (Figure S5) and frequency (Figure S6) of brain regions selected by Boruta indicates that the classifier utilizes a common set of regions in the thalamus and striatum to separate MDMA and methylone from saline, while using specific regions in the hippocampus to separate MDMA from methylone. Taken together, these results demonstrate that combining machine learning and brain-wide mapping can be used to identify and classify drugs that belong to the same chemical group.

### Shapley additive explanation identifies hippocampal and thalamic regions driving the separation of MDMA from methylone

The Boruta selection indicates which regions are informative but not how strongly or in which direction each contributes. We therefore computed Shapley additive explanation (SHAP) values for the MDMA versus methylone classifiers, combining values across the 100 cross-validation splits and retaining regions used in ≥75% of splits (see Methods). Negative SHAP values drive the model toward MDMA and positive values toward methylone. Seven regions met this criterion (Figure 4A), CA1 (0.12) and CA2 (0.11) of the hippocampus, the suprageniculate nucleus of the thalamus (SGN, 0.11), the central amygdalar nucleus (CEA, 0.11), the postsubiculum (POST, 0.10), the septohippocampal nucleus (SH, 0.09), and the gustatory areas (GU, 0.09). In six of the seven, higher c-Fos scores drove the model toward MDMA, only POST drive it towards methylone (Figure 4B). Quantifying the percentage c-Fos change across all 315 regions (Figure 4C), the same set of regions reached significance, CA1, SGN and SH (all q = 0.033) and CA2 (q = 0.049). POST ran in the same direction as its SHAP attribution but did not reach significance (q = 0.057). MDMA produced a higher c-Fos Values in A, C and D increase for SGN, CA2 and SH. Interestingly, in CA1, MDMA and methylone produced opposite effects, with MDMA increased its percentage compared to saline, while methylone decreased.

**Figure 4.**
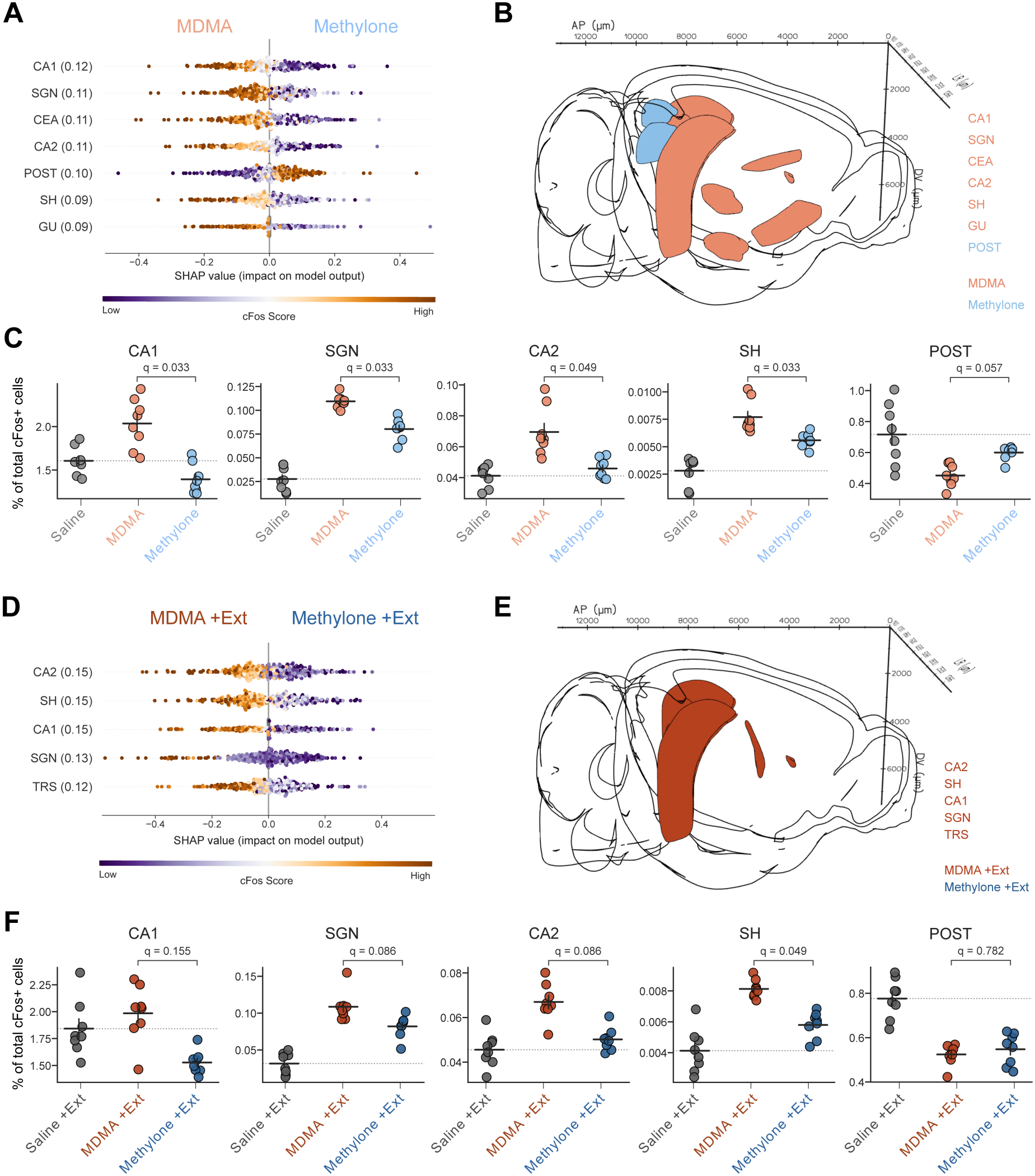
Hippocampal, septal and thalamic regions distinguish the two entactogens. (A) Shapley additive explanation (SHAP) values for the MDMA versus methylone classifier in home cage animals, for the seven regions used in at least 75% of the 100 cross-validation splits, ranked by mean absolute SHAP value (given in parentheses). Each point is one animal in one split, colored by that region’s c-Fos score, with negative values driving the model toward MDMA and positive values toward methylone. (B) Sagittal projection of the regions in A, colored by the drug toward which higher c-Fos in that region drives the model. (C) Regional share of total c-Fos^+^ cells for five of the regions in A, in home cage animals. (D, E) As in A and B, for the comparison between extinction-exposed groups, where five regions met the selection criterion. (F) As in C, for the extinction-exposed groups with the same five regions. In C and F, symbols are individual animals, data are mean ± SEM, the dotted line indicates the mean of the corresponding vehicle group, q values are from two-sided Mann–Whitney tests with Benjamini–Hochberg correction across all 315 regions within each contrast. Significance taken as q < 0.05 (FDR). n = 8 per group.

The SHAP analysis for the MDMA versus methylone post-extinction indicates a similar set of regions, with CA2 (0.15), SH (0.15), CA1 (0.15), SGN (0.13), and the triangular nucleus of the septum (TRS, 0.12) (Figure 4D). Higher c-Fos scores drove the model toward MDMA +Ext on all regions (Figure 4E). Calculating the percentage c-Fos change post-extinction for the same regions from the home cage condition demonstrated that only SH reached significance (q = 0.049), while SGN (q = 0.086), CA2 (q = 0.086), CA1 (q = 0.155), and POST (q = 0.782) no longer meeting the significance criteria. Together these findings indicate that the regions separating MDMA from methylone were concentrated in the hippocampal formation, its septal and thalamic associates, and the central amygdala and gustatory cortex, with MDMA producing a higher c-Fos expression

### Hippocampal SST^+^ neuron activation separates MDMA from methylone

SST interneurons are active participants in fear learning and act as a major source of dendritic inhibition in cortex and hippocampus, gating the output of fear circuits ^31–33^. Across all 48 animals and the 315 regions, 9.3% ± 1.7% (mean ± SD) of SST^+^ neurons were c-Fos^+^, with no difference among groups (Figure 5A). However, since several regions had zero SST^+^c-Fos^+^ neurons, we decided to only include regions with at least 50 SST^+^c-Fos^+^ cells (see Methods; Table S1). This threshold maintained 141 regions, reducing zero SST^+^c-Fos^+^ regions to 1%, with the excluded regions accounting for only 4% of all SST^+^ cells. Preprocessing the SST^+^c-Fos^+^ dataset reduced the median absolute per-region skew from 0.69 to 0.04 and the ratio of highest to lowest per-region standard deviation from 32.9-fold to 1.9-fold. Regional SST activation for all animals is shown in Figure S7.

**Figure 5.**
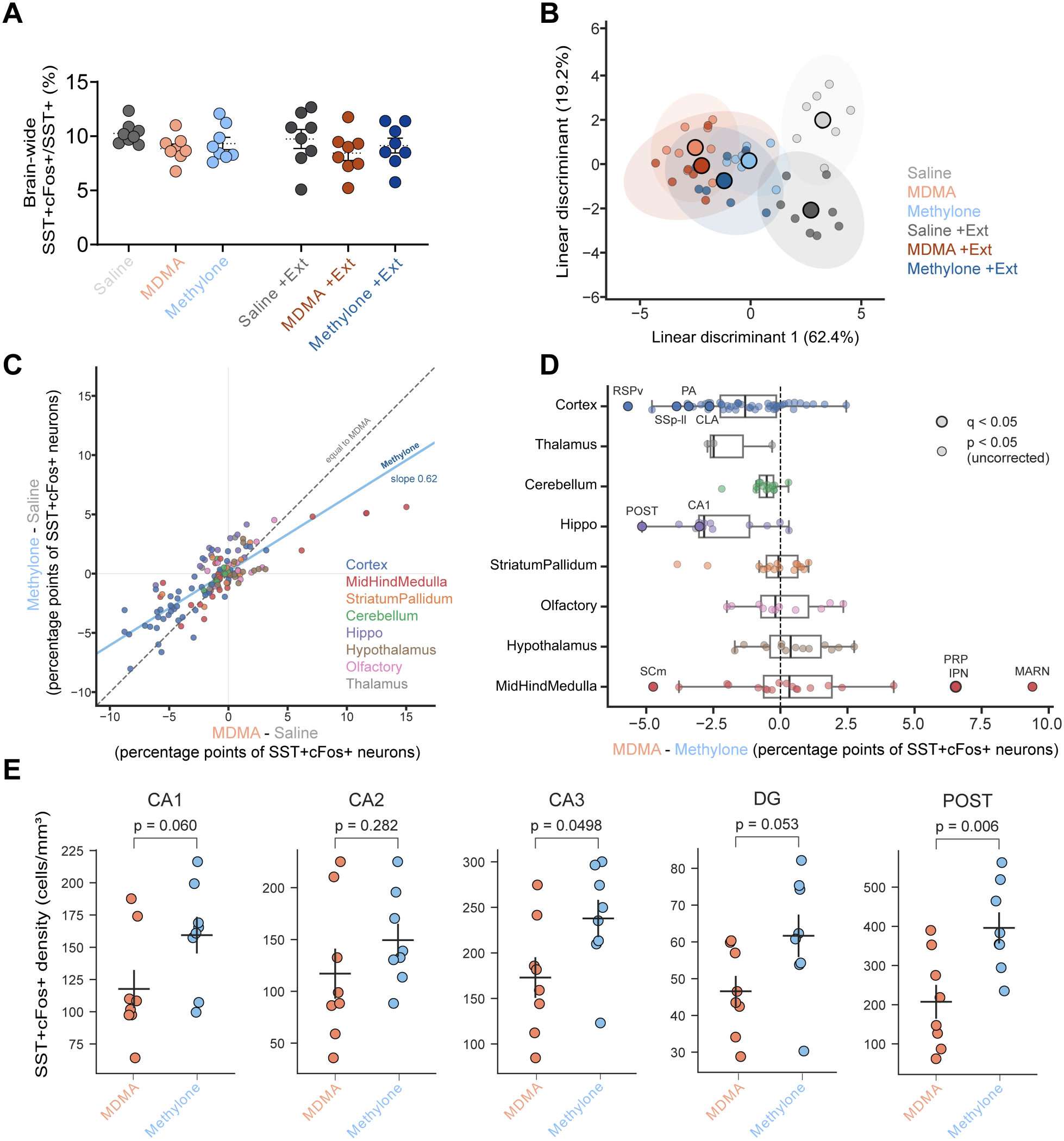
SST interneuron engagement follows a shared pattern at reduced amplitude and reverses in the hippocampus. (A) Brain-wide SST activation, defined as the percentage of SST^+^ neurons that are also c-Fos^+^, for all six groups, compared by one-way ANOVA across the six groups with a Kruskal–Wallis test as a nonparametric check and Levene’s test for homogeneity of variance. (B) Linear discriminant analysis of SST activation scores across the 141 retained regions, plotted as in Figure 2A. (C) Regression plot for SST activation, in which each point is one of 141 regions colored by brain area and the axes show each drug’s mean regional SST activation minus that of saline, in percentage points. Dashed line = identity. Solid line = errors-in-variables (Deming) fit across all 141 regions with no region selection. Slope inset and confidence interval taken as the 2.5th–97.5th percentile of 2,000 bootstrap resamples over animals. (D) Difference in SST activation between MDMA and methylone for all 141 regions, grouped by brain area, where each point is one region, boxes show the median and interquartile range across regions within an area, whiskers extend to 1.5 × IQR, and positive values indicate higher activation under MDMA. Heavy outline = q < 0.05 (FDR). Light outline = uncorrected P < 0.05. q values are from two-sided Mann–Whitney tests with Benjamini–Hochberg correction across all 141 regions. (E) SST^+^c-Fos^+^ cell density in five hippocampal regions specified a priori from the c-Fos analysis, comparing MDMA and methylone in home cage animals by uncorrected two-sided Student’s t tests, with no correction applied across the five regions. In A and E, symbols are individual animals, data are mean ± SEM. n = 8 per group.

Projected onto the first two linear discriminants, the groups separated less than they had for c-Fos (Figure 5B), and a PERMANOVA was correspondingly weaker although still significant (pseudo-F(5,42) = 1.510, R^2^ = 0.152, P = 0.0095), with homogeneous dispersions (PERMDISP F = 1.810, P = 0.2009). Of the nine one-versus-one comparisons, only MDMA versus saline survived correction (R^2^ = 0.164, q = 0.0051), indicating that overall SST activation does not distinguish entactogens.

To assess whether MDMA and methylone differently activate SST, we plotted difference between MDMA and saline (% of SST^+^c-Fos^+^) against the difference between methylone and saline, across the 141 regions (Figure 5C). The two entactogens produced a highly correlated profile from saline (r = 0,81), with a slope of 0.62 (95% CI 0.52–0,85), indicating methylone’s activation of SST is 60% that of MDMA. Further, the differences between the slopes suggest methylone-treatment leads to higher SST activation in the cortex and hippocampus, while MDMA causes higher SST activation in midbrain and medullary regions (Figure 5D).

We quantified the SST^+^c-Fos^+^ density in the same hippocampal regions previously identified as having drug differences in cFos+ (Figure 5E). Remarkably, density was higher for methylone in all the analyzed regions, with significant increase for POST (p = 0.006) and CA3 (p = 0.0498) and trending in DG (p = 0.053) and CA1 (p = 0.060). Methylone engages a larger fraction of hippocampal SST interneurons compared to MDMA, while producing less overall c-Fos, which may be consistent with greater local inhibitory recruitment constraining principal-cell activation (Figure 6). Collectively, these results demonstrate that, despite similar chemical structure and behavior outcomes, MDMA and methylone can be classified accurately based on brain-wide c-Fos patterns. Specifically, we see a difference in the hippocampal CA1 region, with MDMA promoting higher principal neurons c-Fos expression with lower SST activation, while methylone stimulates higher SST activation with lower principal neurons c-Fos expression.

**Figure 6.**
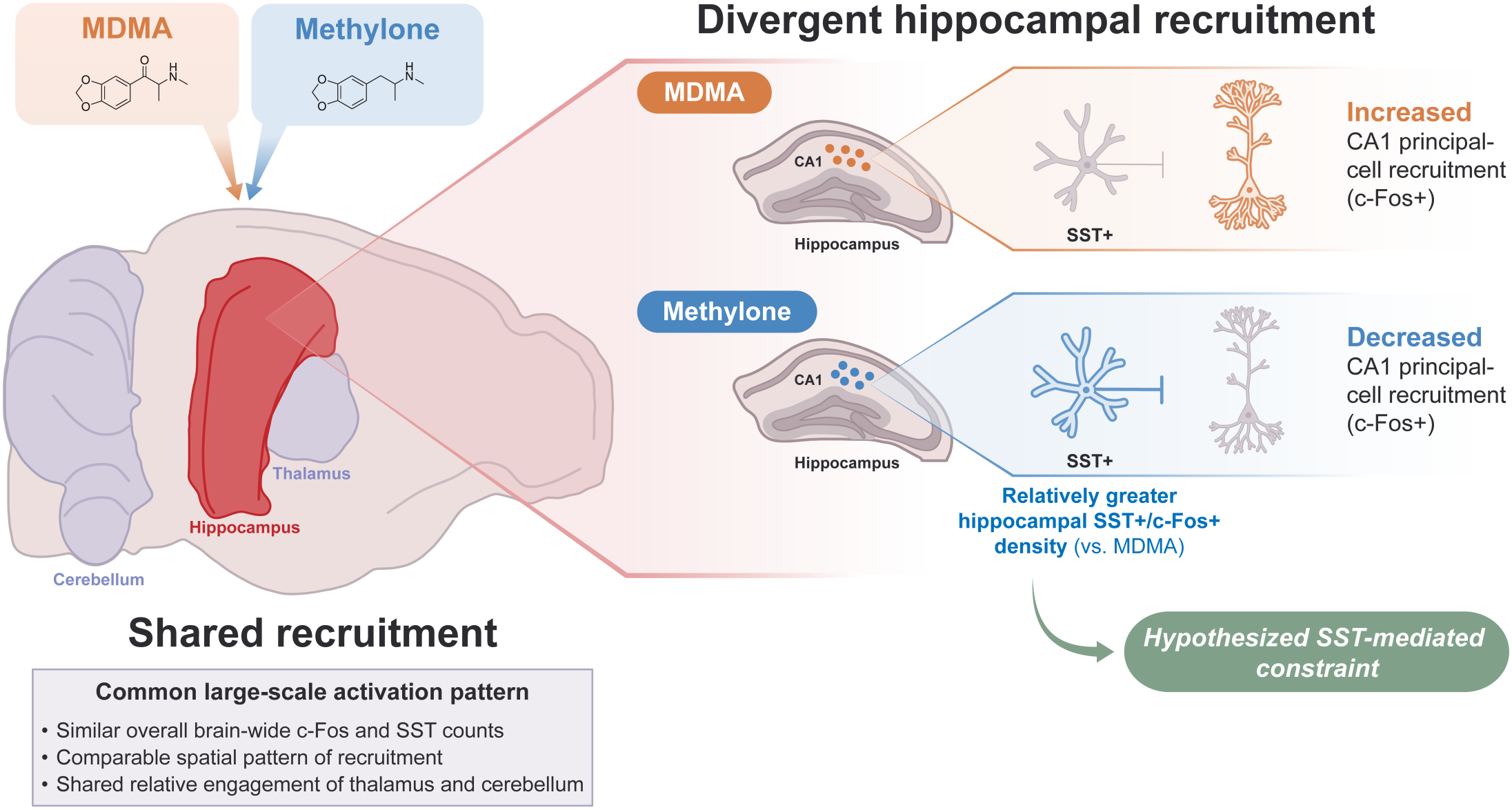
Model of divergent hippocampal recruitment by MDMA and methylone. MDMA and methylone produce overall similar brain-wide c-Fos activation while engaging hippocampal SST differently. MDMA and methylone promote higher relative c-Fos density across the thalamus and cerebellum. However, MDMA and methylone differ on how they engage hippocampal regions. Specifically, MDMA produces a lower SST activation relative to methylone, resulting in higher c-Fos expression in CA1, whereas methylone exhibits higher SST activation, leading to lower c-Fos expression. We propose that the differential c-Fos expression in hippocampal regions that distinguish MDMA from methylone arise from SST-mediated constraint.

## DISCUSSION

This study provides novel insights into the brain-wide patterns of cellular c-Fos expression and SST interneuron activation of two related entactogens, MDMA and methylone. Here we found them to be indistinguishable behaviorally while their brain-wide activity pattern separated reliably, including an opposing arrangement of SST interneuron engagement in the hippocampus. Both compounds suppressed head-twitch response relative to saline, consistent with reports that entactogens evoke minimal 5-HT2A-mediated head-twitch despite substantial serotonin release ^5,26^. In line with previous work ^8–11^, both reduced freezing during extinction recall. Neither of these behavioral assays distinguished the compounds.

However, we found that their brain-wide activity patterns were not the same. A classifier was able to differentiate between drugs with extinction at a rate of 91% and without extinction at a rate of 88%, despite equivalent total c-Fos and SST counts between drug groups. Previously Aboharb and colleagues ^29^ were able to use this machine learning pipeline to distinguish psilocybin from 5-MeO-DMT, ketamine, MDMA and acute fluoxetine at >95% accuracy. Our work indicates that two structural analogs, rather than different pharmacological classes, can have different activation patterns (or “fingerprints”) in the brain. It is also consistent with their observation, and with earlier whole-brain immediate early gene work ^37^, that total c-Fos^+^ cell counts do not differ across drug conditions. This suggests that regional c-Fos patterns may be able to resolve finer pharmacological differences.

SHAP and direct region-level testing indicate that compounds differed on the hippocampal–septal–thalamic network, in which MDMA produced higher c-Fos expression. CA1, CA2, the septohippocampal nucleus and the suprageniculate thalamic nucleus showed higher c-Fos under MDMA in both behavioral conditions. CA1 and CA2 support contextual and social memory respectively ^28,38^, and CA2 has more recently been shown to discriminate a threat-associated from a safety-associated conspecific ^39^. MDMA enhances empathy-like behavior in mice through nucleus accumbens serotonin release ^40^ and is characterized in humans by feelings of closeness and trust ^15^. Neither of our behavioral assays were social, so a difference of this kind could not have been detected, and future work comparing the compounds on a social assay will be needed to determine whether the differential CA1 and CA2 activation corresponds to a behavioral difference.

In those same hippocampal regions, SST interneuron activation was higher in methylone-treated mice. SST interneurons provide dendritic inhibition onto principal cells and regulate their burst output ^41^. Since methylone recruits hippocampal SST interneurons more strongly than MDMA, it likely reduces principal neuron activation (Figure 6). CA1 dendrite-targeting SST interneurons are required for contextual fear learning ^41^, and ventral CA1 SST interneurons are preferentially engaged during extinction retrieval and bidirectionally control fear expression after extinction ^42^. A limitation in our study is that the Allen reference atlas annotates CA1 as a single structure without a dorsal–ventral subdivision ^43^. Future experiments examining the difference in SST activation across CA1 subdivision may clarify the role each specifically plays in extinction-related behaviors. Additionally, cell-type specific calcium imaging through extinction learning could characterize the temporal relationship between SST recruitment and principal neuron activation.

MDMA also diverges from methylone at the receptor level, such that MDMA is a partial agonist of the 5-HT2A and 5-HT2C receptors while methylone lacks direct activity at these receptors ^7^. Other psychedelics like psilocybin reduce SST activation in medial frontal cortex through 5-HT1A ^44^, whereas MDMA excites SST interneurons in entorhinal cortex through 5-HT2A ^45^. Therefore, the different SST activation profile we observed could emerge from distinct binding profiles at the serotonin receptors.

Our data that MDMA and methylone differentially engage the hippocampus may have clinical relevance. The hippocampus has been previously identified as a locus for the impaired contextual discrimination and overgeneralized fear associated with PTSD ^28^. More broadly, this brain-wide cellular mapping combined with machine learning provides a preclinical assay for examining the network differences between the growing number of entactogens being developed.

## ACKNOWLEDGEMENTS

This work was funded in part by the State of Connecticut, Department of Mental Health and Addiction Services, but this publication does not express the views of the Department of Mental Health and Addiction Services or the State of Connecticut. The views and opinions expressed are those of the authors. The authors would like to acknowledge Jessica He for her assistance with designing the overview figure.

## AUTHOR CONTRIBUTIONS

AFR, AG, and APK designed the experiments. AFR and AG performed the experiments and data analysis. AFR and AG assembled the experimental apparatus. JHK, CP, and ACK were responsible for intellectual contributions and manuscript feedback. AFR, AG, and APK were responsible for writing the manuscript.

## ETHICS APPROVAL AND CONSENT TO PARTICIPATE

All experiments were performed in accordance with the protocols approved by the Yale Institutional Animal Care and Use Committee. Written informed consent was not required, as no human participant was involved in this study. All methods were performed in accordance with the relevant guidelines and regulations.

## DISCLOSURES/CONFLICT OF INTEREST STATEMENT

ACK has been a scientific advisor or consultant for Boehringer Ingelheim, Eli Lilly, Empyrean Neuroscience, Freedom Biosciences, Helus Pharma, Mithrilome, Otsuka, and Xylo Bio. A.C.K. has received research support from Intra-Cellular Therapies.

JK (consultations less than $5000/yr) Aptinyx, Inc., BioXcel, Biogen, Idec, MA, Bionomics, Limited (Australia), Boehringer Ingelheim International, Cerevel Pharmaceuticals, Epiodyne, Inc., Esai, Inc., Janssen Research & Development, Jazz Pharmaceuticals, Inc., Otsuka America Pharmaceutical, Inc., PsychoGenics, Inc., Sunovion Pharmaceuticals, Inc., Takeda Pharmaceuticals (Stock/Options) Biohaven Pharmaceuticals, Cartego Therapeutics, Damona Pharmaceuticals, Delix Therapeutics, Inc., EpiVario, Inc., Freedom Biosciences, Neumora Therapeutics, Inc., Response Pharmaceuticals, Rest Therapeutics, Spring Health, Inc, Tempero Bio, Inc, Terran Biosciences, Tetricus Inc (non-monetary support, i.e., provision of drug) Cerevel Pharmaceuticals, Novartis. Dr. Krystal stands to benefit from patents held by Yale University that were licensed to Janssen Pharmaceuticals (ketamine), Biohaven Pharmaceuticals (riluzole), Freedom Biosciences (NMDA-R antagonist plus MTORC inhibitor), and Spring Health (precision medicine strategy). CP has consulted in the past 3 years for Biohaven Pharmaceuticals, Freedom Biosciences, Mind Therapeutics, Loop Bio, and Evecxia Therapeutics; has received research support from Biohaven Pharmaceuticals, Freedom Biosciences, and Transcend Therapeutics; owns equity in Loop Bio and Mind Therapeutics; receives royalties from Oxford University Press and UpToDate; and holds pending patents on pathogenic antibodies in pediatric OCD, on novel small-molecular therapeutics for OCD, and on novel mechanisms of psychedelic drugs.

APK has been a consultant to BioMedX, received research funding from Transcend Therapeutics, Freeedom Biosciences.

APK, CP., JHK, AFR. are co-inventors on a patent application related to psychedelics and entactogens.

## FUNDING

- National Institutes of Health grant K08 MH122733 (APK)
- National Institutes of Health grant R56MH137464 (APK)
- National Institutes of Health grant R21MH134183 (APK)
- Glenn H. Greenberg Fund for Stress and Resilience (APK)
- Brain and Behavior Research Foundation NARSAD Young Investigator Grant (APK)
- Connecticut Mental Health Center, Ribicoff Research Facilities (APK)
- Department of Defense HT9425-23-1-0458 (APK) and P220107P1 (CP)

## SUPPLEMENTARY INFORMATION

### Tissue Collection and Imaging

All samples underwent identical collection, clearing, labeling, and imaging procedures, following the pipeline established by Aboharb, Davoudian and colleagues^29^. Two hours after drug administration, mice were deeply anesthetized with isoflurane and transcardially perfused with phosphate-buffered saline followed by 4% paraformaldehyde in PBS. Brains were post-fixed in 4% paraformaldehyde for 24 h at 4 °C and transferred to 0.1% sodium azide in PBS for storage until clearing. All 48 brains were shipped together to LifeCanvas Technologies (Cambridge, MA) for clearing, immunolabeling, and imaging. Paraformaldehyde-fixed samples were preserved with SHIELD reagents (LifeCanvas Technologies) according to the manufacturer’s instructions,^46^ then delipidated using Clear+ delipidation reagents (LifeCanvas Technologies) at 45 °C for 7 days; a subset of brains cleared over a holiday weekend were delipidated for 9 days. Samples were blocked in Antibody Blocking Solution (LifeCanvas Technologies) containing 5% normal donkey serum (Jackson ImmunoResearch). Immunolabeling was performed in four batches of twelve brains, using the Radiant primary protocol and the SmartBatch+ Secondary Buffer System on a SmartBatch+ device (LifeCanvas Technologies) with eFLASH technology,^47^ which integrates stochastic electrotransport.^48^ Brains were labeled for c-Fos using a rabbit monoclonal antibody (clone EPR20769, Abcam ab214672) at 3.5 µg per brain, and for somatostatin using a rat monoclonal antibody (clone YC7, Santa Cruz Biotechnology sc-47706) at 72 µg per batch of twelve brains, equivalent to 6 µg per brain. Following immunolabeling, samples were incubated in 50% EasyIndex (LifeCanvas Technologies) overnight at 37 °C, then in 100% EasyIndex for 1 day for refractive index matching (RI = 1.52). Samples were imaged on a SmartSPIM axially-swept light sheet microscope (LifeCanvas Technologies) with a 3.6× objective (0.2 NA), at a resolution of 1.8 µm per pixel in x and y and 4 µm steps in z, sampling the entire brain without gaps. Somatostatin was imaged at 488 nm and c-Fos at 647 nm. Imaging was performed blind to treatment condition.

### Registration and cell detection

Samples were registered to the Allen Mouse Brain Common Coordinate Framework by an automated process performed by LifeCanvas Technologies. Registration was performed on tissue autofluorescence, using successive rigid, affine, and b-spline warping algorithms (SimpleElastix). Automated cell detection used a custom convolutional neural network implemented in TensorFlow, applied as two networks in sequence: a fully convolutional detection network based on a U-Net architecture identified candidate positive locations, and a ResNet-based classification network accepted or rejected each location. Using the registration, each detected cell was projected onto the atlas and counted per atlas-defined region. Detection was performed independently for c-Fos^+^ and SST^+^ cells.

### Co-localization

Cells positive in both channels were identified from the distance between detected cell centers. A pair was scored as co-localized if the two cell centers lay within 8 µm of one another and each was the other’s nearest neighbor in the opposite channel. The criterion is therefore symmetric and mutual: it does not reference a mask or a nuclear–somatic relationship and does not depend on which channel is taken as the index. Co-localized cells are referred to throughout as SST^+^c-Fos^+^.

## Data Preprocessing

### Region set and hemisphere merging

Per-animal outputs were parsed at the level of the Allen CCF graph, and the left and right hemispheres of each structure were combined by summing raw counts before any normalization. Counts were then mapped to the 315 non-overlapping Allen summary structures. Fiber tracts and ventricular systems were excluded so that analysis was restricted to grey matter. All 315 structures were retained for the c-Fos analyses. The SST activation analysis used a reduced set defined below.

### Region volumes

Volumes were computed throughout as count ÷ density, both of which are primary detector outputs. Left–right volume correspondence to r = 1.0000. Summed summary-structure volume of 421 mm^3^ per animal, consistent between the c-Fos and SST channels (421.5 and 421.0 mm^3^).

### Normalization and c-Fos scores

For the c-Fos analysis, per-region counts were expressed as a fraction of each animal’s total detected c-Fos^+^ cells across all retained summary structures. This controls for variation in labelling efficiency and overall cell yield between samples. Immunolabeling was performed in four batches of twelve brains and delipidation time varied between 7 and 9 days.

Each region was then transformed with a Yeo–Johnson power transform, with the lambda parameter fitted independently per region by maximum likelihood and scaled by subtracting its median and dividing by its interquartile range (robust scaling). Transformation reduced the median absolute per-region skew from 0.67 to 0.03, with all 315 regions less skewed after transformation, and scaling reduced the ratio of highest to lowest per-region standard deviation from 18,258-fold to 2.4-fold, so that no region dominates the Euclidean distance between animals purely through its units. The values after these three steps are referred to throughout as c-Fos scores. Within the cross-validated classifier, all preprocessing parameters: Yeo–Johnson lambdas; robust-scaling medians; interquartile ranges, were fitted on the training fold only and applied unchanged to the held-out fold. The scores used for ordination and for the permutation tests were fitted once across all 48 animals.

### SST activation fraction

The proportion of SST interneurons expressing c-Fos was computed per region and per animal as SST^+^c-Fos^+^ ÷ SST^+^, where the numerator is the count of mutually nearest-neighbor detections within 8 µm as defined above. Because the SST^+^c-Fos^+^ channel was exported as a density, counts were recovered as density × volume, with volume obtained from the SST channel as count ÷ density. Hemispheres were merged by summing counts in numerator and denominator separately. Regions were required to contain at least 50 SST^+^ cells in every animal, retaining 141 of 315 summary structures and reducing zero-valued observations from 24.1% to 1.0%. The criterion was applied jointly across animals so that all 48 share a common region set, as the distance-based analyses require. The excluded regions hold 4.0% of SST^+^ cells and 1.9% of SST^+^c-Fos^+^ cells, and the brain-wide activation figure is essentially unchanged by their removal (8.8% against 9.0%). The Yeo–Johnson transforms, and robust scaling were applied directly to the fraction, reducing the median absolute per-region skew from 0.69 to 0.04, with 140 of 141 regions less skewed after transformation, and the ratio of highest to lowest per-region standard deviation from 32.9-fold to 1.9-fold. Brain-wide activation is reported per animal (mean ± SD across the 48 animals) so that the value quoted in the text is the mean of the points shown in the figure.

## Machine Learning Pipeline

The classification pipeline follows Aboharb, Davoudian and colleagues^29^, who developed it for brain-wide c-Fos classification of psychedelics and related compounds, with the modifications described at the end of this section. The analysis was performed in Python 3.13.18 using scikit-learn 1.6.. All stochastic steps use a fixed random seed (82590) and are reproducible from the deposited code.

### Region selection

Informative regions were selected with the Boruta procedure,^49^ as implemented in BorutaPy. Boruta is a permutation-based, all-relevant feature selection method. For each region, a “shadow” variant is created by scrambling the group labels of that region’s values, and the shadow variants of all regions are appended to the original matrix. A random forest classifier is fitted to this expanded matrix and returns a feature-importance value for every column. A region counts as a hit in that iteration if its importance exceeds the highest importance achieved by any shadow feature. The procedure is repeated 100 times, so each region accumulates a binomially distributed number of hits, and regions are retained if their hit count exceeds the threshold implied by the cumulative binomial distribution (p = 0.5, alpha = 0.05). Regions therefore compete against the shadows rather than against each other, so the number of regions retained is set by the data rather than fixed in advance and differs between comparisons. Region selection was performed within each training fold, never on the full dataset.

### Classification

c-Fos scores from the selected regions were used to fit a multinomial logistic regression with L2 regularization. The regularization parameter C was fixed at its default value of 1, since the feature set and the hyperparameter are interdependent and results are pooled across many cross-validation splits. The pipeline was evaluated over 100 stratified cross-validation splits. In each split, 75% of the animals in each group (six per group) were used to fit the preprocessing parameters, run region selection, and train the model, and the remaining 25% (two per group) were held out. Confusion matrices were averaged across splits and row normalized. Six-way accuracy is the mean of the diagonal. Predicted class probabilities were pooled across splits to construct composite precision–recall curves, and performance is summarized as the area under the precision–recall curve. To ask whether the brain-wide map carries drug identity, behavioral condition, or both, the averaged six-way confusion matrix was collapsed along each factor of the design, summing rows and columns within drug (ignoring extinction arm) or within extinction arm (ignoring drug) and re-normalizing. Accuracy at each level is compared to its own chance rate: 1/6 for the six-way problem, 1/3 for drug identity, and 1/2 for extinction condition.

The nine planned comparisons were additionally run as one-versus-one binary classifiers using the identical pipeline. For every model, real and label-shuffled data were analyzed identically, and shuffled performance is reported alongside the real result.

### Shapley additive explanation

Boruta identifies which regions are informative but not how strongly or in which direction each contributes. Feature contributions were therefore quantified with Shapley additive explanation,^50^ computed on held-out test data with a linear explainer. The explainer was run with correlation-dependent feature perturbation for the binary comparisons, which distributes credit across correlated regions. For multiclass models the explainer requires interventional perturbation, which was used accordingly. SHAP values were pooled across the 100 splits. Regions are shown only if selected in at least 75% of splits and are ranked by the absolute mean difference in SHAP value between the two conditions. The sign convention follows the classifier’s output: for the MDMA-versus-methylone models, negative SHAP values drive the prediction toward MDMA and positive values toward methylone. Regions are rendered anatomically in the color of the drug evoking the higher c-Fos score in that region.

### Modifications from the published pipeline

The preprocessing, Boruta selection, regularized regression and SHAP attribution steps are as described in Aboharb, Davoudian et al.^29^. The modifications performed in this study go as follows: (1) The design is a crossed 3 × 2 of drug and behavioral condition and the six-way confusion matrix is additionally collapsed along each factor to separate drug identity from behavioral condition. (2) A second marker channel (somatostatin) and a derived measure, the fraction of SST^+^ neurons co-expressing c-Fos, are introduced. (3) Permutational multivariate tests (PERMANOVA, PERMDISP) were run upstream of classification. Here, ordination remains descriptive, but inference is drawn from both the permutation tests and the classifier, which are independent of one another. (4) Pairwise effect sizes are evaluated against an empirical null generated separately for each comparison. (5)Left and right hemisphere counts were summed before normalization, and region volumes were recomputed from the primary detector outputs.

### Statistics

Behavioral data and total cell counts were analyzed in Prism (GraphPad 11.1.0). Head-twitch counts, and Day 3 freezing proportions were compared across the three treatment groups by one-way ANOVA with Tukey’s multiple comparisons test. Total c-Fos^+^ and SST^+^ cell counts were compared by two-way ANOVA with drug and extinction condition as factors, followed by Tukey’s multiple comparisons test. Brain-wide SST activation was compared by one-way ANOVA across the six groups, with a Kruskal–Wallis test as a nonparametric check and Levene’s test for homogeneity of variance. Data are shown as individual values with mean ± SEM, or as box plots were stated in the legend. All multivariate and permutation analyses were performed in Python 3.13.18 using NumPy 2.4.6, pandas 2.2.3, SciPy 1.16.3, statsmodels 0.15.0 and scikit-learn 1.6.1, with a fixed random seed (82590).

### Multivariate group comparisons

Differences in the brain-wide pattern were tested by permutational multivariate analysis of variance (PERMANOVA) on Euclidean distances between animals in the 315-dimensional (c-Fos) or 141-dimensional (SST) scaled space, with 99,999 permutations. Effect size is reported as R^2^, the proportion of total distance-variance attributable to group, and centroid separation as d, the Euclidean distance between group centroids in the full scaled space. Homogeneity of multivariate dispersion was tested by PERMDISP on the same distance matrices, both for the omnibus test and for each pairwise comparison, since a significant PERMANOVA can reflect a difference in location, in spread, or both, and only the first is a group difference in the usual sense.

### Planned comparisons

Nine comparisons were specified in advance: each drug against its vehicle in both behavioral arms, the two entactogens against one another in both arms, and the effect of extinction within each drug condition. p values were corrected across these nine by the Benjamini–Hochberg procedure.

### Two-way design

The crossed design was tested by two-way PERMANOVA on principal-coordinate scores, partitioning variance into drug, extinction, and their interaction, with each term tested against a null generated by Freedman–Lane permutation of the reduced-model residuals (99,999 permutations). The two-way test pools all 24 extinction animals against all 24 home cage and therefore has greater power than any single eight-versus-eight pairwise comparison. Main effects and pairwise results are reported together for this reason.

### Region-level comparison

Regional differences in SST activation were tested only for MDMA versus methylone, restricting the family to 141 tests rather than nine times that number. Each region was compared by Mann–Whitney U test, with p values corrected across the 141 regions by Benjamini–Hochberg. Effect size is reported both as Cohen’s d and as the difference in percentage points of SST neurons active. At eight versus eight the smallest attainable Mann–Whitney p is 1.55 × 10^−4^, corresponding to complete separation of the two groups, regions reaching this value are at the resolution limit of the design rather than merely strongly significant. Whether the direction of regional effects was organized by anatomical division was tested by Kruskal–Wallis on Cohen’s d across the eight divisions.

### Anatomical rendering

Regions were rendered on the Allen CCF (‘allen_mouse_25um’) using brainrender,^51^ in a sagittal view with a fixed camera across all panels, colored by the direction of the effect.

### Software

Analyses were performed in Python 3.13.18 using NumPy 2.4.6, pandas 2.2.3, scikit-learn 1.6.1, SciPy 1.16.3, statsmodels 0.15.0, seaborn 0.13.2, matplotlib 3.10.0, SHAP 0.54.1, BorutaPy 0.4.3 and brainrender 2.2.4. Behavioral analyses used Prism (GraphPad 11.1.0). The analysis pipeline is adapted from Aboharb, Davoudian et al.^29^, with modifications described above. PERMANOVA, PERMDISP and the Freedman–Lane two-way permutation were implemented directly rather than taken from an existing package. All permutation tests use a fixed random seed and are reproducible from the deposited code.

**Table S1.** Choice of the minimum SST^+^ cell threshold for region-level SST analysis. The table shows a range of thresholds, from 0 to 500 SST+ cells, calculated from the 315 summary regions and their retained: number of regions; percentage of total regions; regions with zero SST+c-Fos+ cells; activation fraction. The threshold was applied jointly across animals, so that all 48 share a single region set. We chose ≥ 50 SST^+^ cells in every animal (bold): this removes almost all empty observations (24.1% → 1.0% zero rows) while retaining 141 regions (44.8%), and the 174 discarded regions together hold only 4.0% of all SST^+^ cells and 1.9% of all SST^+^ c-Fos^+^ cells. Higher thresholds give marginal further gains in cleanliness at a substantial cost in anatomical coverage.

| **Minimum SST<sup>+</sup> cells per region, in every animal** | **Regions retained (of 315)** | **Regions retained (%)** | **Region × animal rows with zero SST<sup>+</sup> c-Fos<sup>+</sup> cells (%)** | **Median activation fraction** |
|---|---|---|---|---|
| 0 | 315 | 100.0 | 24.1 | 0.042 |
| 10 | 188 | 59.7 | 3.0 | 0.065 |
| 25 | 166 | 52.7 | 1.8 | 0.071 |
| 50 | 141 | 44.8 | 1.0 | 0.078 |
| 100 | 114 | 36.2 | 0.5 | 0.086 |
| 200 | 90 | 28.6 | 0.2 | 0.095 |
| 500 | 64 | 20.3 | 0.1 | 0.100 |

**Figure S1.**
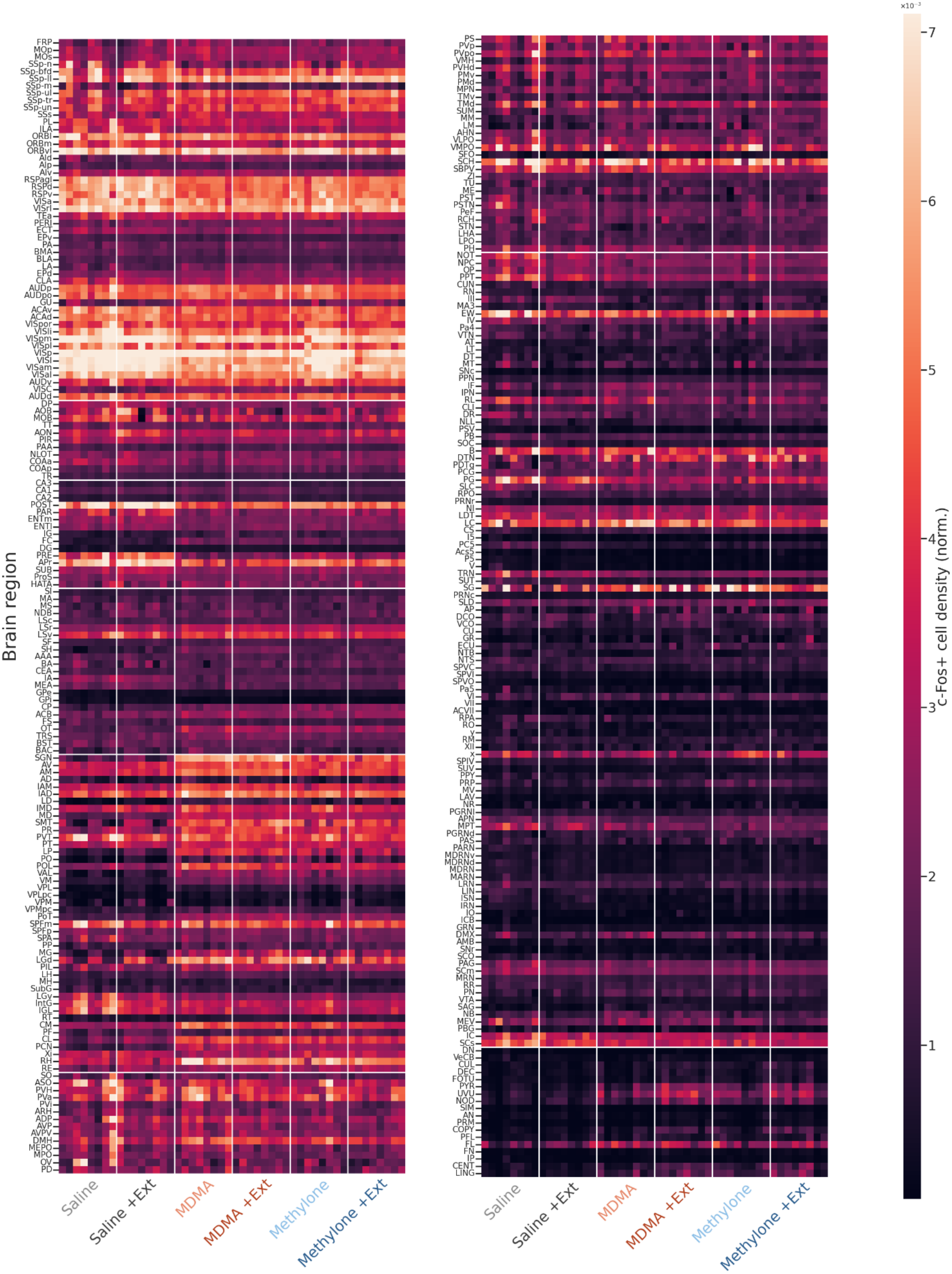
Brain-wide c-Fos^+^ cell density across all regions and animals. Heatmap of c-Fos^+^ cell density for every brain region in every animal, with each region’s count normalized by the total c-Fos^+^ count of that brain and by the region’s volume. Rows are brain regions, ordered by brain area with white lines separating areas. Columns are individual animals, grouped by condition and separated by white lines. The color scale is shared across both halves of the figure, which are continued left to right for legibility. n = 8 per group.

**Figure S2.**
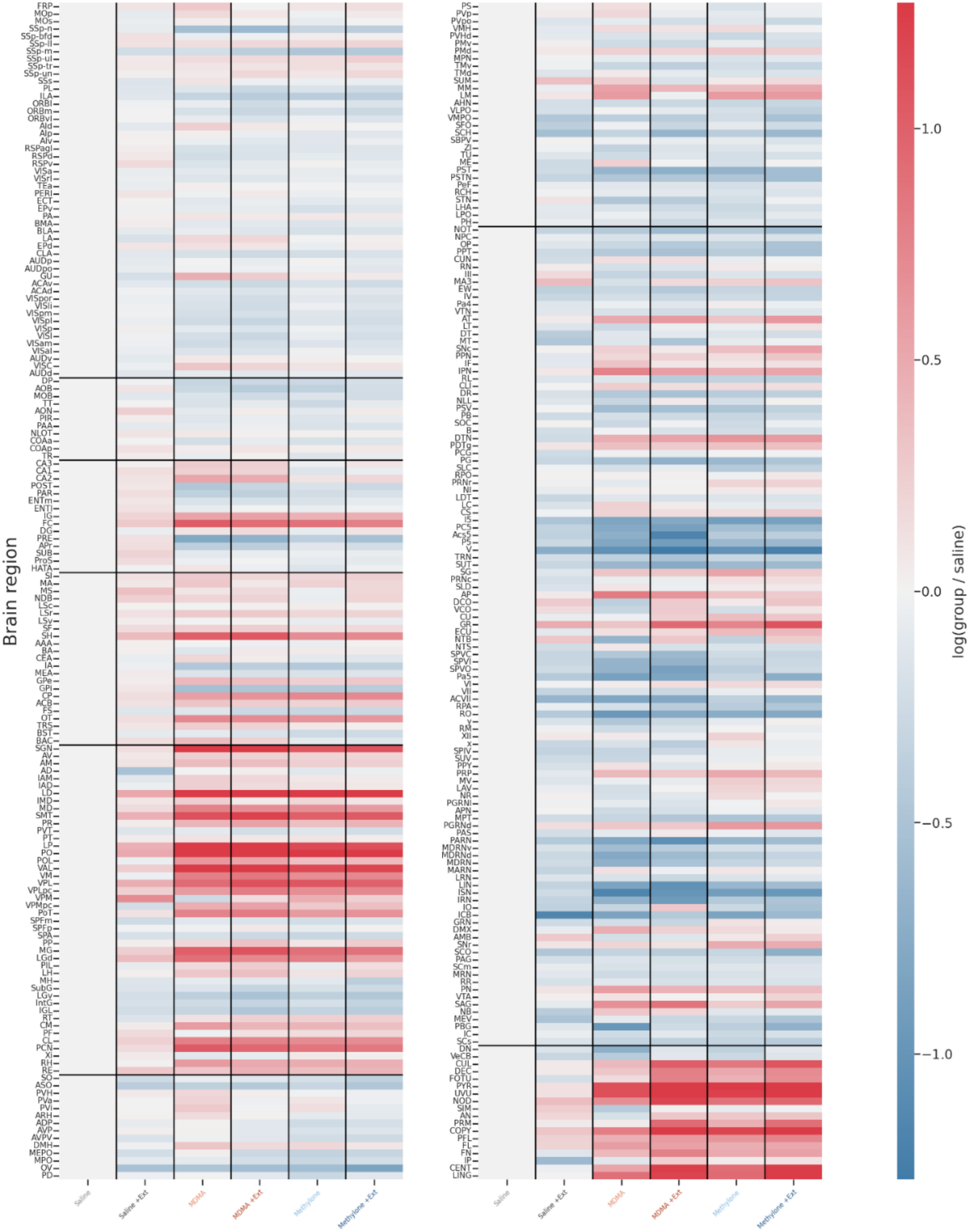
Regional c-Fos^+^ cell density expressed relative to home cage saline. Heatmap of the log ratio of each group’s mean regional c-Fos^+^ cell density relative to home cage saline group. Rows are brain regions, ordered by brain area with black lines separating areas. Columns are the five remaining conditions. Red indicates higher relative density than undisturbed saline and blue indicates lower. Both entactogens, with and without extinction, show higher relative density across the thalamus and cerebellum and lower relative density across sensory trigeminal and medullary structures. n = 8 per group.

**Figure S3.**
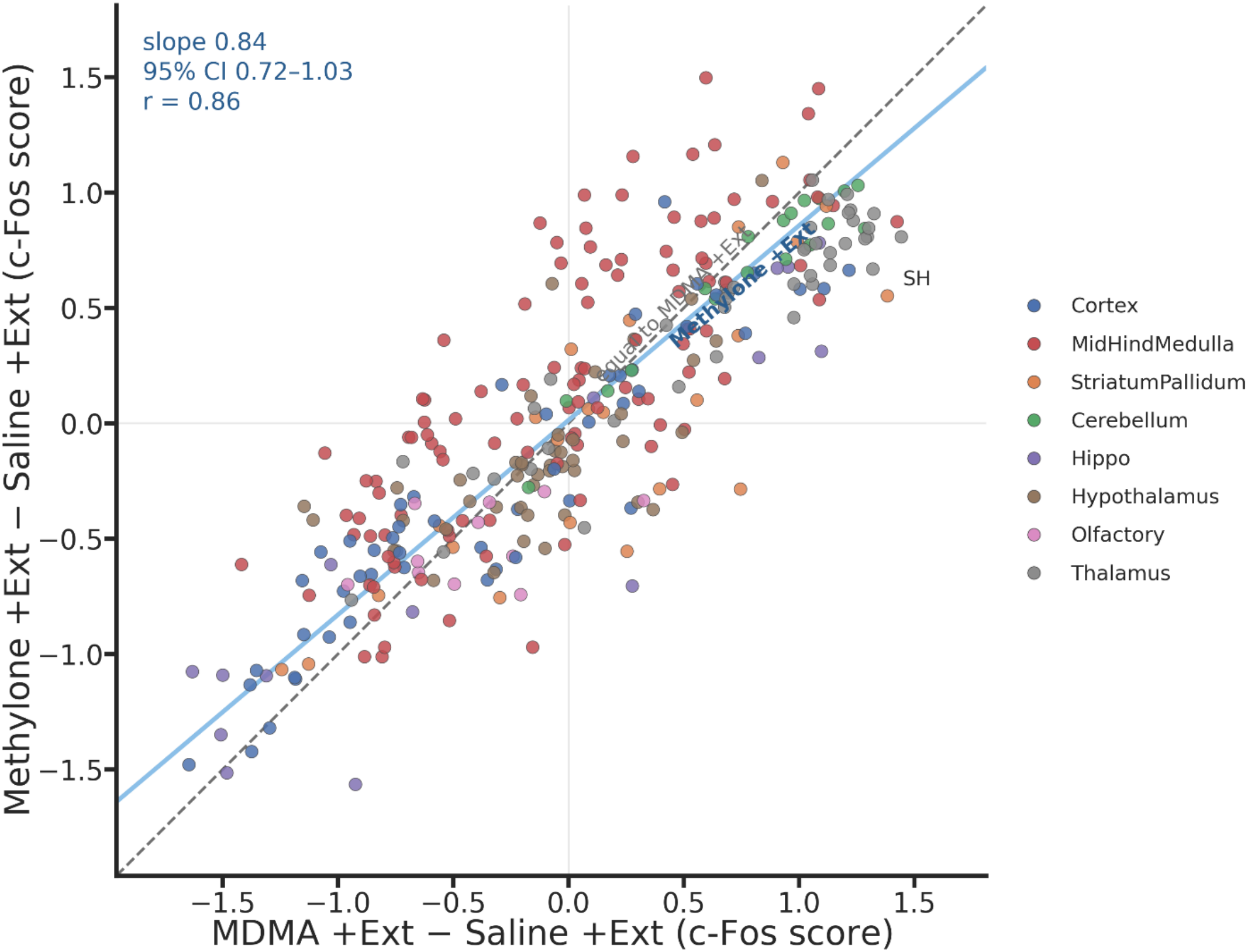
MDMA +Ext versus methylone +Ext differences from saline +Ext. Each point is one of 315 brain regions colored by brain area, and the axes show each drug’s mean c-Fos score minus that of the saline +Ext group. Dashed line = identity. Solid line = errors-in-variables fit across all 315 regions. Confidence interval 2.5th–97.5th percentile of 2,000 bootstrap resamples over animals. Pearson correlation inset. Labeled regions are those reaching q < 0.05 in the direct region-level comparison. n = 8 per group.

**Figure S4.**
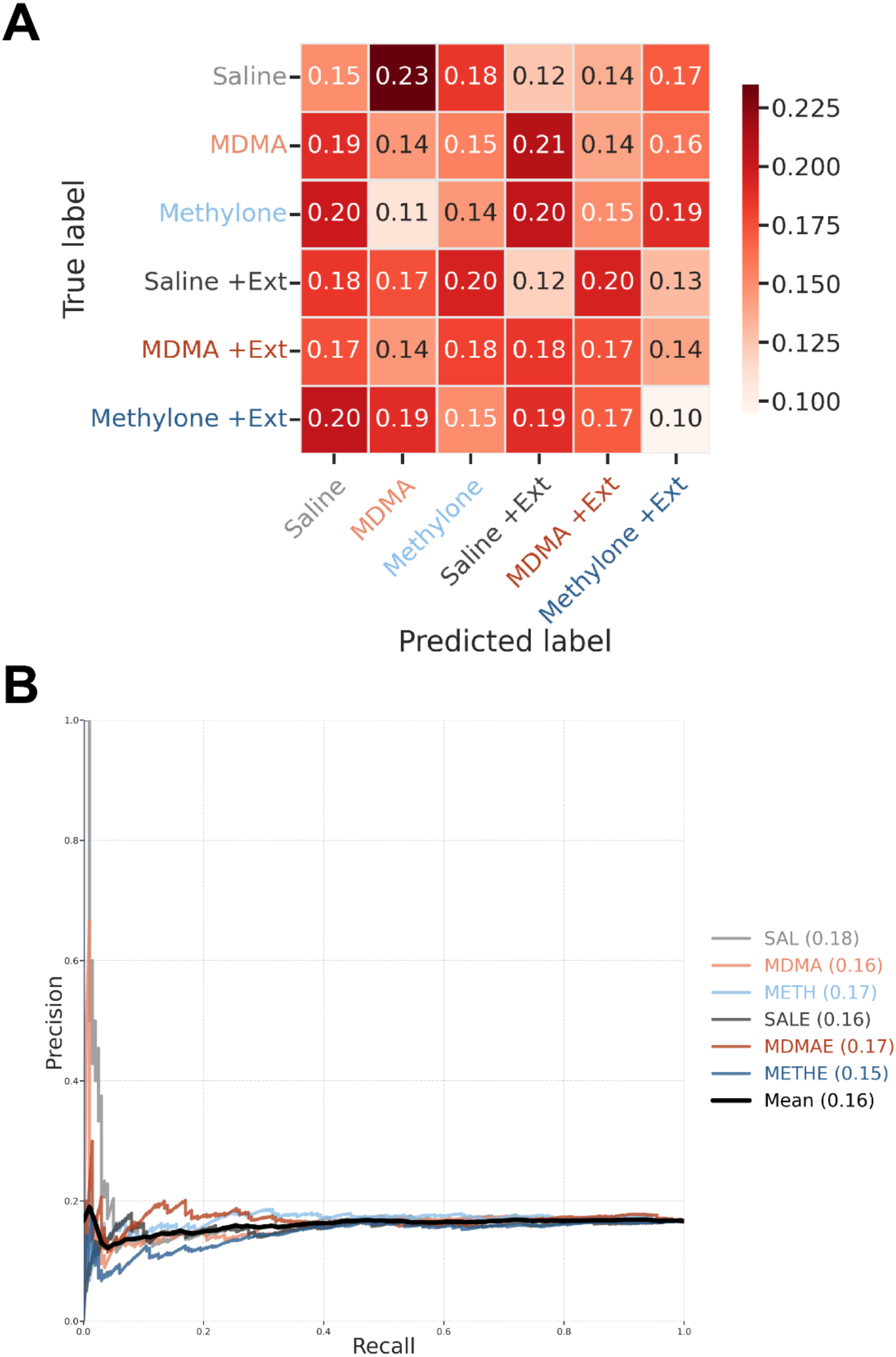
Classifier performance with shuffled group labels. (A) Confusion matrix for six-way classification after shuffling group labels, averaged across 100 stratified cross-validation splits. Rows = true group. Columns = predicted group. Values are proportions and rows sum to 1. (B) Precision–recall curves for each group under the same shuffled-label condition, pooled across splits. Mean AUC = 0.16. Shuffling was performed within each split before any preprocessing, region selection or model fitting, so that the entire pipeline was applied identically to real and shuffled data. n = 8 per group, 100 splits.

**Figure S5.**
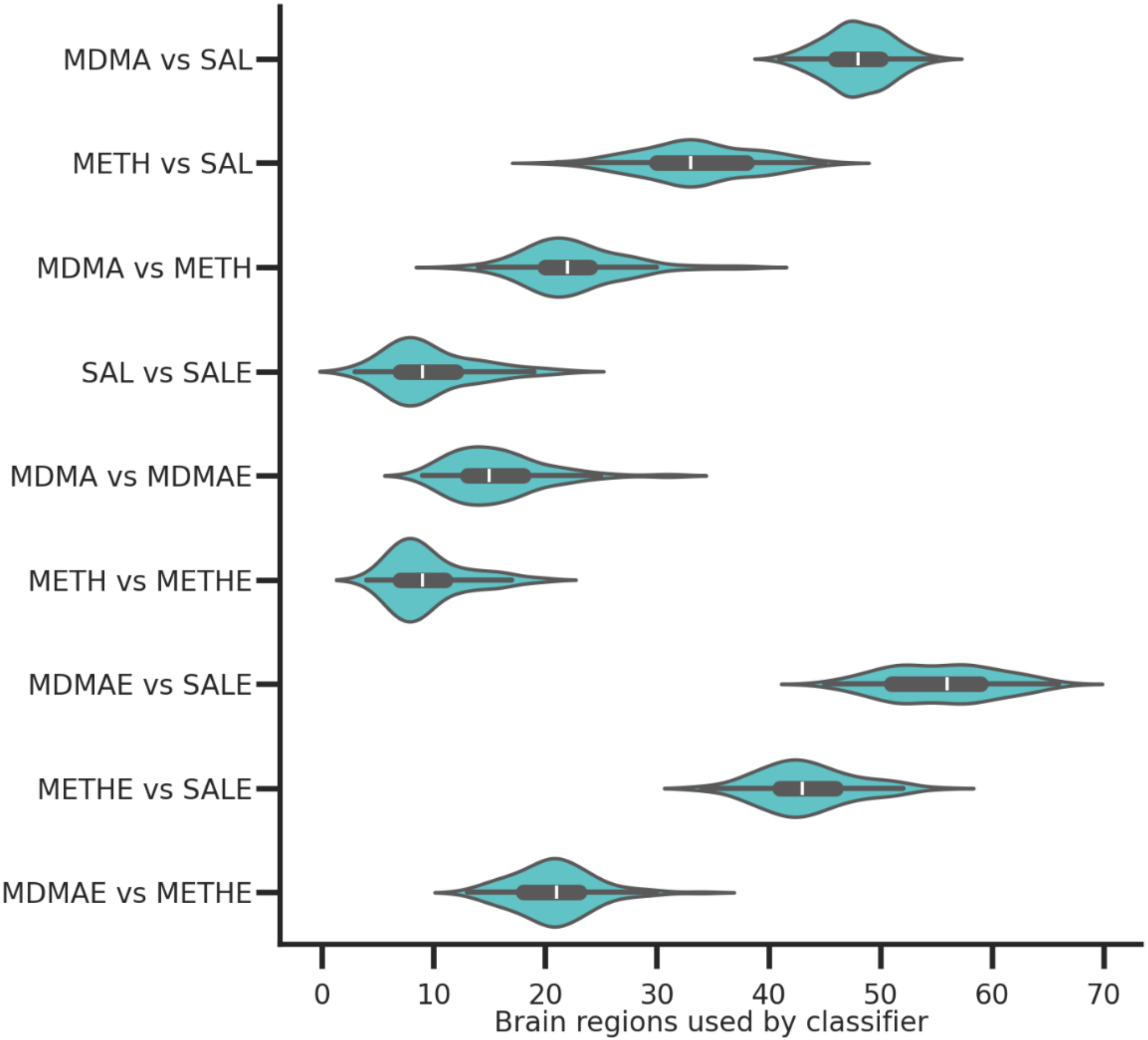
Number of brain regions selected by the Boruta procedure for each comparison. Distribution across 100 stratified cross-validation splits of the number of brain regions retained by the Boruta method for each of the nine one-versus-one comparisons: MDMAE vs METHE = 21; METHE vs SALE = 43; MDMAE vs SALE = 56; METH vs METHE = 9; MDMA vs MDMAE = 15; SAL vs SALE = 9; MDMA vs METH = 22; METH vs SAL = 33; MDMA vs SAL = 48. Boxes are the interquartile range. White marker indicates the median. n = 8 per group.

**Figure S6.**
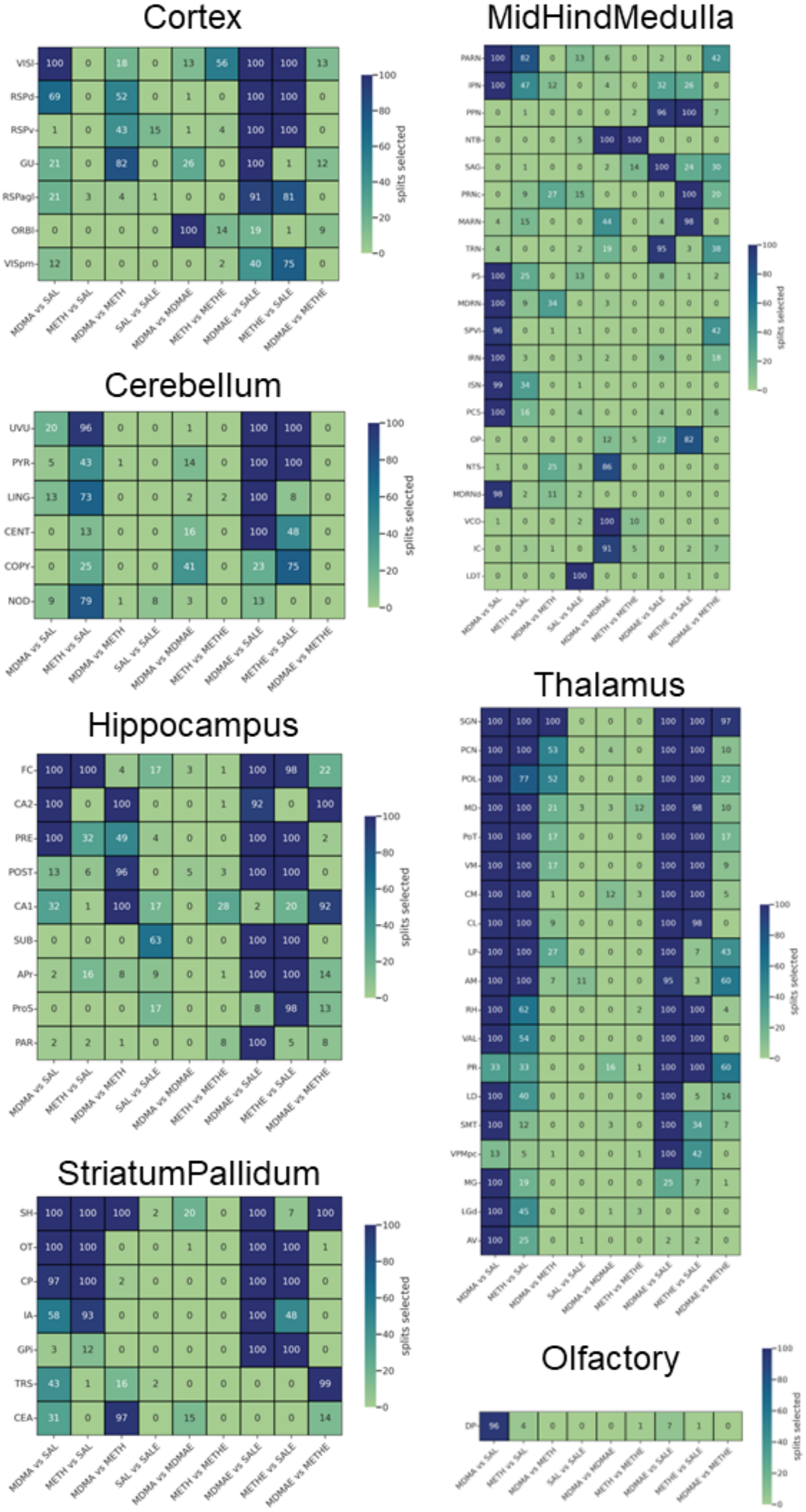
Frequency with which individual brain regions were selected across cross-validation splits. For each of the nine one-versus-one comparisons, the proportion of the 100 stratified cross-validation splits in which each brain region was retained by the Boruta procedure. Rows are brain regions and columns are comparisons. Different comparisons drew on largely non-overlapping sets of regions, with thalamic, hippocampal, striatal, and cerebellar structures each featuring prominently in different contrasts. n = 8 per group, 100 splits.

**Figure S7.**
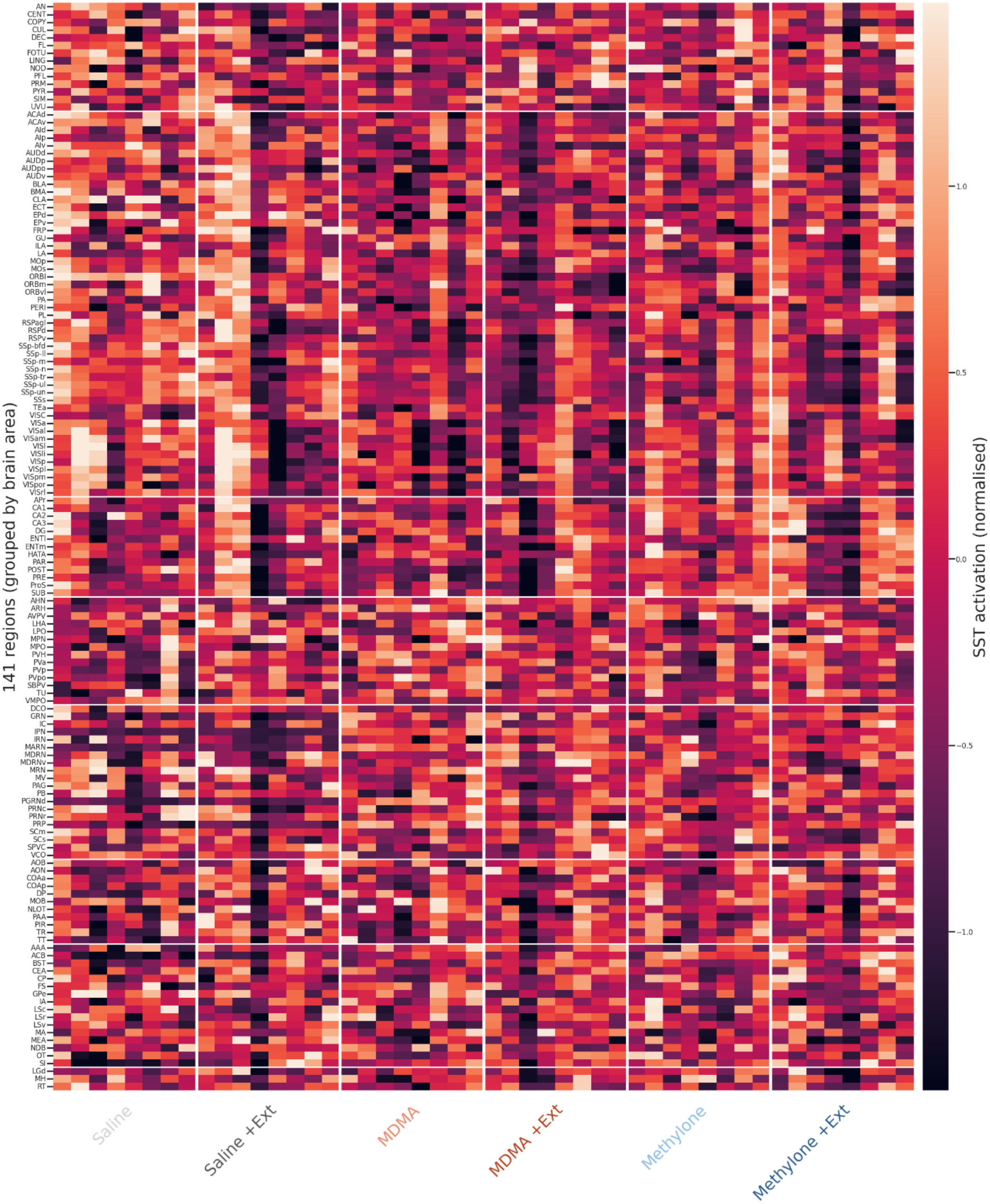
Regional SST activation across all retained regions and animals. Heatmap of SST activation, defined as the fraction of SST^+^ neurons in a region that are also c-Fos^+^, after per-region Yeo-Johnson transformation and robust scaling. Rows are the 141 regions retained by the ≥ 50 SST^+^ cell threshold (Table S1), ordered by brain area with white lines separating areas. columns are individual animals, grouped by condition. n = 8 per group.

## REFERENCES

1. Milad MR, Quirk GJ. Fear extinction as a model for translational neuroscience: ten years of progress. Annu Rev Psychol. 2012;63:129–151. doi:10.1146/annurev.psych.121208.131631

2. Milad, M. R., et al. (2009). Neurobiological basis of failure to recall extinction memory in posttraumatic stress disorder. Biological Psychiatry, 66(12), 1075–1082.

3. Maren S, Quirk GJ. Neuronal signalling of fear memory. Nat Rev Neurosci. 2004;5:844–852. doi:10.1038/nrn1535

4. Bradley R, Greene J, Russ E, Dutra L, Westen D. A multidimensional meta-analysis of psychotherapy for PTSD. Am J Psychiatry. 2005;162:214–227. doi:10.1176/appi.ajp.162.2.214

5. Nichols DE. Differences between the mechanism of action of MDMA, MBDB, and the classic hallucinogens. Identification of a new therapeutic class: entactogens. J Psychoactive Drugs. 1986;18:305–13. 10.1080/02791072.1986.10472362

6. Nichols DE. Entactogens: how the name for a novel class of psychoactive agents originated. Front Psychiatry. 2022;13:863088 10.3389/fpsyt.2022.863088.

7. Warner-Schmidt J, Stogniew M, Mandell B, Rowland RS, Schmidt EF, Kelmendi B. Methylone is a rapid-acting neuroplastogen with less off-target activity than MDMA. Front Neurosci. 2024;18:1353131. doi:10.3389/fnins.2024.1353131

8. Young MB, Andero R, Ressler KJ, Howell LL. 3,4-Methylenedioxymethamphetamine facilitates fear extinction learning. Transl Psychiatry. 2015;5:e634.

9. Young MB, Norrholm SD, Khoury LM, Jovanovic T, Rauch SAM, Reiff CM, et al. Inhibition of serotonin transporters disrupts the enhancement of fear memory extinction by 3,4-methylenedioxymethamphetamine (MDMA). Psychopharmacology (Berl). 2017;234:2883–2895. doi:10.1007/s00213-017-4684-8

10. Warner-Schmidt J, Stogniew M, Mandell B, Kelmendi B. Methylone promotes neurite outgrowth and has long-lasting effects on fear extinction learning. Neuropsychopharmacology. 2026;51:631–640

11. Chou D, et al. Methylone regulates fear memory and amygdala activity. Prog Neuropsychopharmacol Biol Psychiatry. 2025;136:111198.

12. Mitchell JM, Bogenschutz M, Lilienstein A, Harrison C, Kleiman S, Parker-Guilbert K, et al. MDMA-assisted therapy for severe PTSD: a randomized, double-blind, placebo-controlled phase 3 study. Nat Med. 2021;27:1025–1033. doi:10.1038/s41591-021-01336-3

13. Mitchell JM, Ot’alora G M, van der Kolk B, Shannon S, Bogenschutz M, Gelfand Y, et al. MDMA-assisted therapy for moderate to severe PTSD: a randomized, placebo-controlled phase 3 trial. Nat Med. 2023;29:2473–2480. doi:10.1038/s41591-023-02565-4

14. Jones A, Warner-Schmidt J, Kwak H, Stogniew M, Kelmendi B. Efficacy and safety of the neuroplastogen TSND-201 for PTSD: a randomized clinical trial. JAMA Psychiatry. 2026;83(5). NCT05741710

15. Poyatos L, Pérez-Mañá C, Hladun O, Núñez-Montero M, de la Rosa G, Martín S, et al. Pharmacological effects of methylone and MDMA in humans. Front Pharmacol. 2023;14:1122861 10.3389/fphar.2023.1122861

16. U.S. Food and Drug Administration. Complete Response Letter for NDA 215455 (midomafetamine capsules). August 8, 2024. https://download.open.fda.gov/crl/CRL_NDA215455_20240808.pdf

17. Transcend Therapeutics. Transcend Therapeutics receives Breakthrough Therapy designation for TSND-201 (methylone) for the treatment of PTSD. News release. PR Newswire. July 10, 2025. Accessed December 2, 2026

18. US Food and Drug Administration. FDA accelerates action on treatments for serious mental illness following executive order. News release. April 24, 2026. Accessed December 2, 2026

19. Khom S, Nguyen JD, Vandewater SA, Grant Y, Roberto M, Taffe MA. Selfadministration of entactogen psychostimulants dysregulates GABA and kappa opioid receptor signaling in the central nucleus of the amygdala of female Wistar rats. Front Behav Neurosci. 2021;15:780500. 10.3389/fnbeh.2021.780500

20. Hagino Y, Takamatsu Y, Yamamoto H, Iwamura T, Murphy DL, Uhl GR, et al. Effects of MDMA on extracellular dopamine and serotonin levels in mice lacking dopamine and/or serotonin transporters. Curr Neuropharmacol. 2011;9:91–5. 10.2174/157015911795017254

21. Baumann MH, Ayestas MA, Partilla JS, Sink JR, Shulgin AT, Daley PF, et al. The designer methcathinone analogs, mephedrone and methylone, are substrates for monoamine transporters in brain tissue. Neuropsychopharmacology. 2012;37:1192–1203. doi:10.1038/npp.2011.304

22. Simmler LD, Buser TA, Donzelli M, Schramm Y, Dieu LH, Huwyler J, et al. Pharmacological characterization of designer cathinones in vitro. Br J Pharmacol. 2013;168:458–470. doi:10.1111/j.1476-5381.2012.02145.x

23. Fleckenstein, Annette E. and Glen R. Hanson. “Impact of psychostimulants on vesicular monoamine transporter function.” European journal of pharmacology 479 1–3 (2003): 283-9. DOI:10.1016/J.EJPHAR.2003.08.077

24. Yaffe D, Forrest LR, Schuldiner S. The ins and outs of vesicular monoamine transporters. J Gen Physiol. 2018;150:671–682. 10.1085/jgp.201711980

25. Eiden LE, Weihe E. VMAT2: a dynamic regulator of brain monoaminergic neuronal function interacting with drugs of abuse. Ann NY Acad Sci. 2011;1221:67–76. 10.1111/j.1749-6632.2010.05906.x

26. Rosado AF, Yu AL, Yang J-H, Rondeau J, Floris G, Basu A, et al. α2-Adrenergic receptor modulates 5-HT2A-mediated behavioral effects of MDMA and psilocybin in mice. Mol Psychiatry. 2026;31(11):6433–6444. doi:10.1038/s41380-026-03713-1

27. Sierra-Mercado D, Padilla-Coreano N, Quirk GJ. Dissociable roles of prelimbic and infralimbic cortices, ventral hippocampus, and basolateral amygdala in the expression and extinction of conditioned fear. Neuropsychopharmacology. 2011;36:529–538.

28. Maren S, Phan KL, Liberzon I. The contextual brain: implications for fear conditioning, extinction and psychopathology. Nat Rev Neurosci. 2013 Jun;14(6):417–28. doi: 10.1038/nrn3492.

29. Aboharb F, Davoudian PA, Shao L-X, Liao C, Rzepka GN, Wojtasiewicz C, et al. Classification of psychedelics and psychoactive drugs based on brain-wide imaging of cellular c-Fos expression. Nat Commun. 2025;16:1590. doi:10.1038/s41467-025-56850-6

30. Renier N, Adams EL, Kirst C, Wu Z, Azevedo R, Kohl J, et al. Mapping of brain activity by automated volume analysis of immediate early genes. Cell. 2016;165:1789–1802. doi:10.1016/j.cell.2016.05.007

31. Cummings KA, Clem RL. Prefrontal somatostatin interneurons encode fear memory. Nat Neurosci. 2020;23:61–74. PMID: 31844314. doi:10.1038/s41593-019-0552-7

32. Wolff SBE, Gründemann J, Tovote P, Krabbe S, Jacobson GA, Müller C, et al. Amygdala interneuron subtypes control fear learning through disinhibition. Nature. 2014;509:453–458. doi:10.1038/nature13258

33. Zhang X, Lan Z, Huang Y, Li Y, Wang Z, Sun J, Zhou Y, Bao H, Fan X, Yang J, Yang X, Li C, Yang X, Kuang Y, Zhou M, He G, Takahashi E, Frankland PW, Li W. Identification of somatostatin+ inhibitory engrams for extinction in the basolateral amygdala. Proc Natl Acad Sci U S A. 2026 Mar 24;123(12):e2511528123. doi: 10.1073/pnas.2511528123

34. González-Maeso J, Weisstaub NV, Zhou M, Chan P, Ivic L, Ang R, et al. Hallucinogens recruit specific cortical 5-HT2A receptor-mediated signaling pathways to affect behavior. Neuron. 2007;53:439–52. 10.1016/j.neuron.2007.01.008

35. de la Fuente Revenga M, Shin JM, Vohra HZ, Hideshima KS, Schneck M, Poklis JL, et al. Fully automated head-twitch detection system for the study of 5-HT2A receptor pharmacology in vivo. Sci Rep. 2019;9:14247 10.1038/s41598-019-49913-4

36. Jefferson SJ, Gregg I, Dibbs M, Liao C, Wu H, Davoudian PA, et al. 5-MeO-DMT modifies innate behaviors and promotes structural neural plasticity in mice. Neuropsychopharmacology. 2023;48:1257–66. 10.1038/s41386-023-01572-w

37. Davoudian PA, Shao LX, Kwan AC. Shared and Distinct Brain Regions Targeted for Immediate Early Gene Expression by Ketamine and Psilocybin. ACS Chem Neurosci. 2023 Feb 1;14(3):468–480. doi: 10.1021/acschemneuro.2c00637.

38. Hitti FL, Siegelbaum SA. The hippocampal CA2 region is essential for social memory. Nature. 2014 Apr 3;508(7494):88–92. doi: 10.1038/nature13028.

39. Kassraian P, Bigler SK, Gilly Suarez DM, Shrotri N, Barnett A, Lee HJ, Young WS, Siegelbaum SA. The hippocampal CA2 region discriminates social threat from social safety. Nat Neurosci. 2024 Nov;27(11):2193–2206. doi: 10.1038/s41593-024-01771-8.

40. Rein B, Raymond K, Boustani C, Tuy S, Zhang J, St Laurent R, Pomrenze MB, Boroon P, Heifets B, Smith M, Malenka RC. MDMA enhances empathy-like behaviors in mice via 5-HT release in the nucleus accumbens. Sci Adv. 2024 Apr 26;10(17):eadl6554. doi: 10.1126/sciadv.adl6554.

41. Lovett-Barron M, Kaifosh P, Kheirbek MA, Danielson N, Zaremba JD, Reardon TR, Turi GF, Hen R, Zemelman BV, Losonczy A. Dendritic inhibition in the hippocampus supports fear learning. Science. 2014;343(6173):857–863. doi:10.1126/science.1247485

42. Lacagnina AF, Dong TN, Iyer RR, Boesch LF, Khan S, Mohamed MK, Clem RL. Ventral hippocampal interneurons govern extinction and relapse of contextual associations. Cell Rep. 2024 Nov 26;43(11):114880. doi: 10.1016/j.celrep.2024.114880.

43. Wang Q, Ding SL, Li Y, Royall J, Feng D, Lesnar P, Graddis N, Naeemi M, Facer B, Ho A, Dolbeare T, Blanchard B, Dee N, Wakeman W, Hirokawa KE, Szafer A, Sunkin SM, Oh SW, Bernard A, Phillips JW, Hawrylycz M, Koch C, Zeng H, Harris JA, Ng L. The Allen Mouse Brain Common Coordinate Framework: A 3D Reference Atlas. Cell. 2020 May 14;181(4):936–953.e20. doi: 10.1016/j.cell.2020.04.007.

44. Davoudian PA, Jiang Q, Knox CA, Savalia NK, Shao LX, Wilson J, Weiner AM, Chong CW, Liao C, Nothnagel JD, Sakurai T, Kwan AC. Psilocybin reshapes cortical inhibition through selective interneuron recruitment. bioRxiv [Preprint]. 2026 Apr 17:2026.04.16.718963. doi: 10.64898/2026.04.16.718963.

45. de Filippo R, Rost BR, Stumpf A, Cooper C, Tukker JJ, Harms C, Beed P, Schmitz D. Somatostatin interneurons activated by 5-HT2A receptor suppress slow oscillations in medial entorhinal cortex. Elife. 2021 Mar 31;10:e66960. doi: 10.7554/eLife.66960.

46. Park Y-G, Sohn CH, Chen R, McCue M, Yun DH, Drummond GT, et al. Protection of tissue physicochemical properties using polyfunctional crosslinkers. Nat Biotechnol. 2019;37(1):73–83. doi:10.1038/nbt.4281

47. Yun, D.H., Park, YG., Cho, J.H. et al. Uniform volumetric single-cell processing for organ-scale molecular phenotyping. Nat Biotechnol 43, 2031–2042 (2025). 10.1038/s41587-024-02533-4

48. Kim SY, Cho JH, Murray E, Bakh N, Choi H, Ohn K, et al. Stochastic electrotransport selectively enhances the transport of highly electromobile molecules. Proc Natl Acad Sci U S A. 2015;112(46):E6274–E6283. doi:10.1073/pnas.1510133112

49. Kursa MB, Rudnicki WR. Feature selection with the Boruta package. J Stat Softw. 2010;36(11):1–13.

50. Lundberg SM, Lee S-I. A unified approach to interpreting model predictions. Adv Neural Inf Process Syst. 2017;30:4765–4774.

51. Claudi F, Tyson AL, Petrucco L, Margrie TW, Portugues R, Branco T. Visualizing anatomically registered data with brainrender. eLife. 2021;10:e65751.

